# Kinetic tuning of sFRP-family extracellular carriers diversifies their regulation of Wnt signaling

**DOI:** 10.64898/2026.12.06.771703

**Authors:** Alexandra Cao, Gavin Schlissel, Pulin Li

## Abstract

Extracellular carriers control when, where, and how strongly signaling ligands act, yet closely related carriers can either enhance or inhibit the same signal. Comparing secreted Frizzled-related proteins (sFRPs), Wnt carriers, we find that carrier activity arises from a balance between Wnt surface enrichment, which promotes receptor engagement, and Wnt sequestration. Evolutionary changes, including a divergent disulfide bond, independently tune surface and ligand binding, producing paralog-, concentration-, and context-dependent activation or inhibition. sFRPs therefore do not act as static ligand sinks or presenters. Instead, they repeatedly capture Wnt, transition between surface and non-surface states, release it, and recycle. Thus, carrier function is governed by cycling kinetics, rather than equilibrium affinity alone, establishing a framework to predict and engineer extracellular control of ligand signaling.

## Introduction

Cell-cell communication relies on the precise spatial and temporal control of secreted signaling ligands. Extracellular carrier proteins, defined as factors that bind, transport, sequester, or present ligands, constitute a critical layer of spatiotemporal control. Such proteins operate across diverse signaling pathways and tissue contexts, and their dysregulation has been implicated in tumor progression, inflammation and respiratory diseases (*1*–*10*). In principle, engineered carriers could localize therapeutic proteins to selected cells or tissues, prolong or restrict their range of action, and tune their activity without modifying the ligand protein sequence. Yet the governing principles of carrier function remain poorly defined. Individual carriers have been reported to enhance or inhibit ligand activity, and to accelerate or restrict ligand dispersal (*11*–*17*). These apparently contradictory behaviors have led to system-specific descriptions of carrier function, limiting both our ability to predict how a carrier will act in a new biological context and the rational design of synthetic carriers to control therapeutic protein activity.

Secreted Frizzled-related proteins (sFRPs) exemplify this problem. sFRPs regulate Wnt signaling in diverse developmental and disease settings (*18, 19*). They are secreted glycoproteins that are divided into three subfamilies based on sequence homology (*20*–*22*). Because sFRPs contain a cysteine-rich domain (CRD) homologous to that of Frizzled (Fzd) receptors and bind Wnt ligands, they were initially viewed as Wnt antagonists that sequester ligands away from receptors (*15, 23*–*30*). However, endogenous sFRPs can be required for Wnt activity, and exogenously supplied sFRPs can either enhance or inhibit Wnt signaling, depending on paralog, concentration, and tissue context (**Fig. 1A**) (*17, 31*–*44*). These apparently conflicting observations reflect a deeper mechanistic complexity of sFRPs and highlight a broader problem: carrier proteins cannot be classified simply as antagonists or agonists. Their function emerges from how they reshape ligand availability in space and time across different contexts.

**Figure 1.**
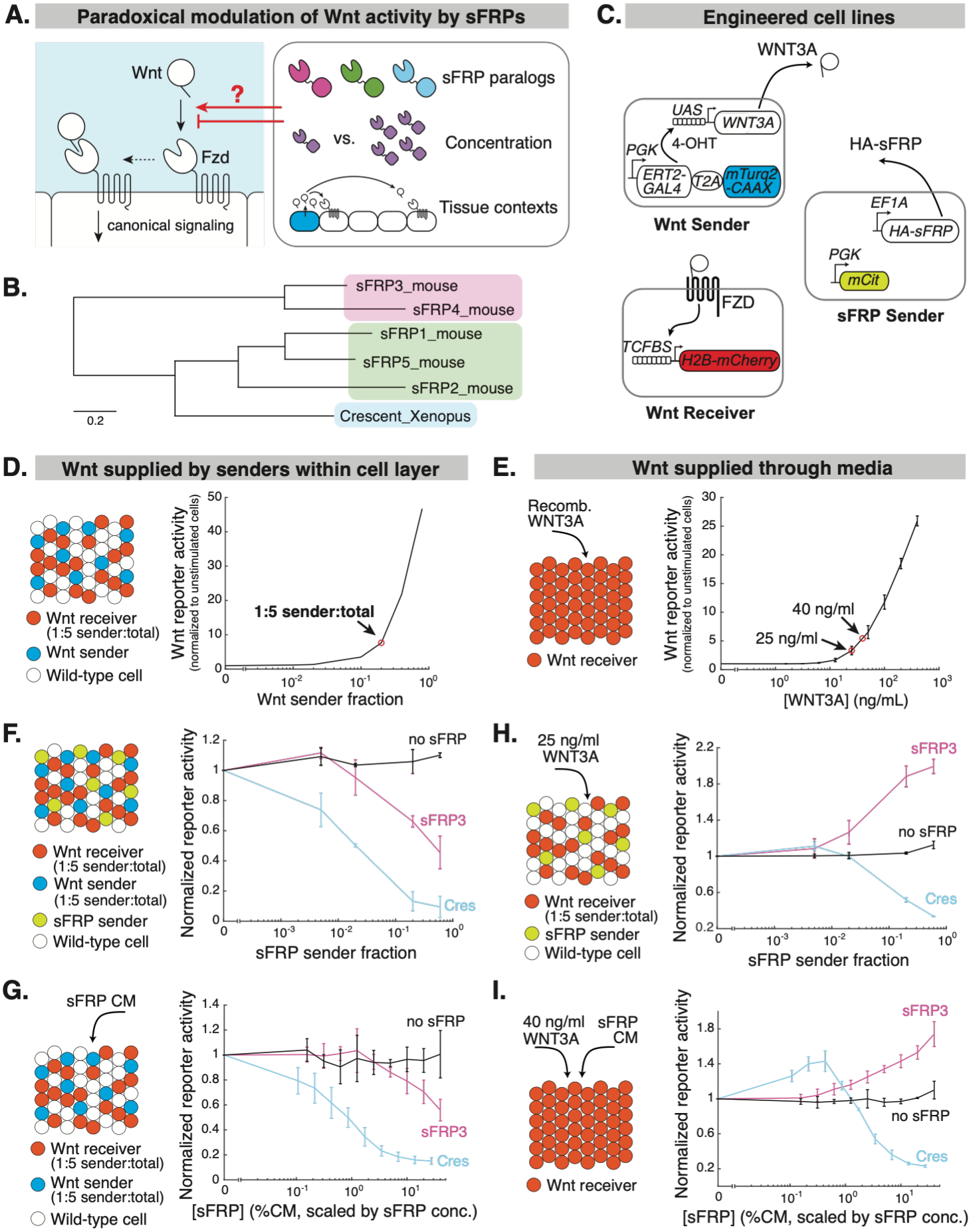
sFRPs can enhance or inhibit canonical Wnt signaling. **(A)** Whether sFRPs enhance or inhibit Wnt activity varies across natural signaling contexts, due to functional differences between sFRP paralogs, sFRP concentration, or tissue features such as the location of a Wnt source relative to responding cells. **(B)** Phylogenetic analysis of sFRP family members by IQ-TREE, obtained by comparison of full-length amino-acid sequences (*20*–*22*). Branch lengths indicate evolutionary divergence. **(C)** Cell line designs in wild-type NIH 3T3 cells. Wnt senders constitutively express GAL4 fused to a mutant estrogen receptor (ERT2) and mTurquoise2-CAAX, enabling production of WNT3A upon induction with 4-hydroxytamoxifen (4-OHT). A 12×TCF binding-site driving H2B-mCherry expression is used to report canonical Wnt pathway activity in Wnt receivers. sFRP senders constitutively express H2B-mCitrine under a PGK promoter and HA-tagged sFRP under an EF1A promoter. **(D)** Reporter activity in Wnt receivers cocultured with wild-type WNT3A senders. Senders were titrated with wild-type cells to achieve different WNT3A doses. Mean reporter activity is normalized to unstimulated Wnt receivers. **(E)** Reporter activity in Wnt receivers treated with different doses of recombinant WNT3A. Mean reporter activity normalized to untreated Wnt receivers is reported as mean±SD (n=3 biological replicates per group). Wnt sender fraction (**D**) or recombinant WNT3A doses (**E**) selected for subsequent experiments are circled in red. **(F)** Reporter activity in four-way coculture of Wnt senders, Wnt receivers, sFRP senders, and wild-type NIH 3T3 cells. Wnt senders and Wnt receivers were each plated at a 1:5 ratio to the total number of cells, and sFRP senders were titrated with wild-type cells to achieve different doses of sFRP. **(G)** Same as panel (F), but instead of coculturing with sFRP senders, cells are treated with different doses of sFRP conditioned media. [sFRP] across conditions is scaled by the relative concentrations of sFRP produced by each sender cell line, as measured by Western blot (**Fig. S1A**). **(H)** Same as panel (F), but cells are treated with 25 ng/ml recombinant WNT3A instead of being cocultured with WNT3A senders. **(I)** Same as panel (G), but Wnt receivers are only treated with 40 ng/ml recombinant WNT3A and titrated sFRP conditioned media. For panels (F)-(I), mean reporter activity normalized to the “no sFRP” condition is reported as mean±SD (n=2 for E, n=5 for F, n=3 for G, n=3 for H biological replicates per group).

Here, using sFRP-Wnt interaction as a model system, we resolve apparent contradictions in carrier function and establish a biophysical principle by which carriers switch between agonistic and antagonistic activities. By combining evolutionary comparison, synthetic engineering, quantitative imaging, and kinetic modeling, we show that these opposing effects reflect a balance between two sFRP functions: enriching Wnt on the cell surface and sequestering it away from receptors. This balance is tuned by sFRP paralog, concentration, and signaling context. Notably, an evolutionarily divergent disulfide bond promotes antagonistic activity by limiting productive Wnt release. Our findings support a dynamic carrier-cycling model in which carriers repeatedly transition through distinct states to partition ligands between surface and non-surface compartments. The kinetics of transit through these states, rather than the equilibrium affinity, determine whether a carrier enhances or suppresses signaling. More broadly, this framework highlights non-equilibrium kinetic control, rather than equilibrium affinities, as a critical and tunable parameter for engineering carriers that regulate extracellular protein activity.

### sFRPs enhance or inhibit Wnt signaling in a paralog-, concentration-, and context-dependent manner

A significant challenge in studying sFRP activity, especially *in vivo*, is determining how Wnt signaling outcomes depend on numerous context-specific factors, including the sFRP paralogs involved, concentration of sFRP, or tissue features such as the relative locations of Wnt secretion and responding cells (**Fig. 1A**). To quantitatively dissect all these features in a single system, we reconstituted sFRP-Wnt interactions in cell culture. Mammals encode five sFRPs (sFRP1–5), whereas the entire Crescent subfamily has been lost from mammals (**Fig. 1B**) (*45*). To systematically compare different sFRP paralogs, we constructed clonal NIH 3T3 cell lines that secrete full-length sFRP family proteins with N-terminal fusion of an HA tag (sFRP senders) (**Figs. 1C, S1A**). Additionally, we constructed and validated a Wnt sender cell line that secreted human WNT3A upon the addition of 4-hydroxytamoxifen (4-OHT) (**Figs. 1C, S2B)**. We also engineered a Wnt receiver cell line that harbors a transcription reporter for canonical Wnt signaling based on the TOPFlash design (*46, 47*). The reporter responded to both mouse WNT3A supplied as recombinant proteins and human WNT3A produced by cocultured sender cells in a dose-dependent manner (**Fig. 1D-E**).

To compare the activities among different sFRP proteins, we cocultured Wnt senders, Wnt receivers, and sFRP senders. The ratio between Wnt senders and receivers was chosen to achieve ∼20% of activity observed at the maximum Wnt dose, to allow for observation of both agonistic and antagonistic effects by sFRPs **(Fig. 1D)**. Under this setup, both sFRP3 and Crescent suppressed canonical Wnt signaling, with Crescent acting as a stronger inhibitor (**Fig. 1F**). The same antagonistic effects were preserved when sFRPs were supplied through conditioned media to the Wnt sender-receiver coculture (**Fig. 1G**).

In contrast, when receiver cells were stimulated with WNT3A that was supplied either as recombinant proteins or through conditioned media produced by the same WNT3A senders, sFRP activities became more complex. sFRP3 enhanced Wnt signaling across a broad range of concentrations, whereas Crescent mildly enhanced Wnt signaling at lower concentrations and strongly suppressed Wnt signaling at higher concentrations (**Figs. 1H-I, S1B**). These activities did not rely on how sFRPs were supplied to the cells or the WNT3A concentration, and were consistent between HA-tagged sFRPs and purified untagged sFRP proteins **(Fig. S1C-D**). In contrast, sFRPs had no effect on canonical Wnt signaling induced by a small-molecule agonist Chiron, which bypasses the receptors to activate the Wnt pathway, suggesting that sFRPs exert both the agonistic and antagonistic effects through regulation of extracellular WNT3A (**Fig. S1E**).

Together, these results revealed a rich complexity in how sFRPs regulate canonical Wnt signaling potency, with paralog-, concentration- and context-dependent effects. Crescent acted primarily as an antagonist to WNT3A across a wide range of concentrations and independent of how WNT3A is supplied. In contrast, sFRP3 suppressed Wnt signaling when WNT3A was directly delivered by sender cells adjacent to receiver cells, but enhanced signaling activity of media-supplied WNT3A. Moreover, other mammalian sFRP paralogs were qualitatively similar to sFRP3 (**Fig. S1F**). The results are consistent with previously reported sFRP-associated phenotypes that have either enhanced or diminished Wnt signaling (*23*–*38*).

### sFRP activity correlates with its capability to enrich Wnt on the cell surface

Although the antagonistic effect of sFRPs can be simply attributed to sequestering Wnt away from Fzd receptors, such a model cannot explain the agonistic function of sFRP3. Frzb, the *Xenopus* homolog of sFRP3, was previously shown to recruit Wnt8a to heparan sulfate clusters on cell surfaces in *Xenopus* embryos (*48*). We therefore asked whether sFRPs enhance WNT3A signaling potency by enriching it on the cell surface, increasing the local WNT3A concentration near Fzd receptors. To visualize the surface WNT3A, we engineered a Halo-WNT3A fusion protein based on a published *Drosophila* TurboID-Wg fusion design (**Figs. 2A, S2A**) (*49*). Halo-WNT3A was effectively secreted outside sender cells, activated receiver cells with comparable potency to wild-type WNT3A, and preserved sFRP signaling phenotypes (**Fig. S2B-E**). By directly quantifying surface localization of Halo-WNT3A supplied through media, we found that its surface abundance was strongly correlated with measured signaling activity. At concentrations that enhanced Wnt signaling, sFRP3 significantly enriched Halo-WNT3A on the cell surface. Meanwhile, at concentrations that suppressed Wnt signaling, Crescent depleted Halo-WNT3A from cell surface (**Figs. 2B-D, S3A-B**). At comparable concentrations in the media, we also observed more sFRP3 localized to the cell surface than Crescent, suggesting a higher surface affinity for sFRP3 than Crescent. These opposing effects were preserved whether cells were fixed before labeling or labeled live with a membrane-impermeable Halo dye, confirming that the enriched Halo-WNT3A was localized to the cell surface, rather than being internalized (**Fig. S4A-C**).

**Figure 2.**
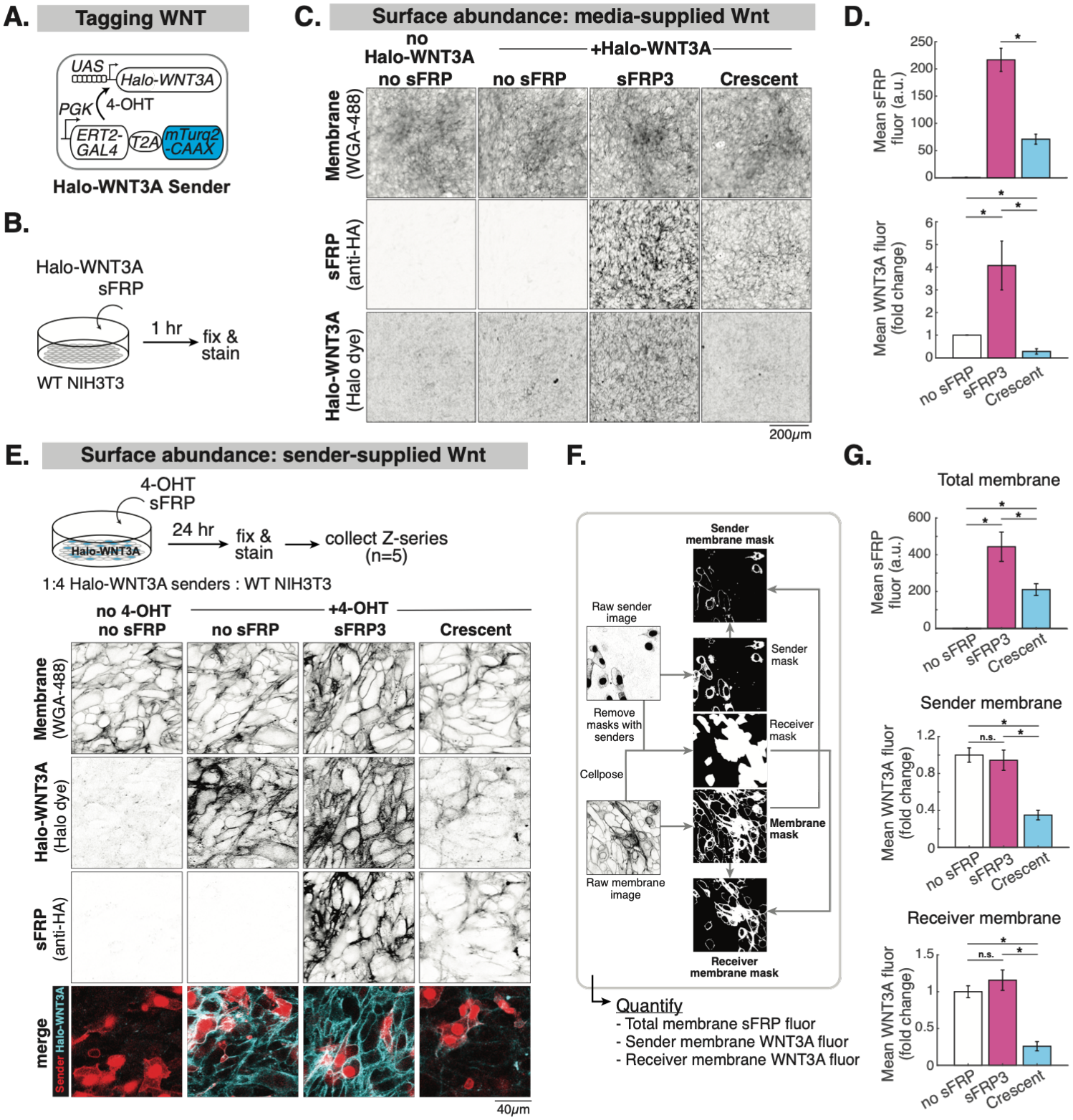
The agonistic effect of sFRPs correlates with their ability to concentrate WNT3A on cell surfaces. **(A)** Halo-WNT3A senders constitutively express GAL4-ERT2 and mTurquoise2-CAAX, enabling production of Halo-tagged WNT3A upon induction with 4-OHT. **(B)** Wild-type NIH 3T3 cells were treated with HA-sFRP and Halo-WNT3A conditioned media for 1 hour, then fixed and stained under non-permeabilizing conditions. **(C)** Surface localization of HA-sFRP and Halo-WNT3A in cells treated as described in panel (B). **(D)** Quantification of HA-sFRP and Halo-WNT3A surface localization in cells treated as in panel (C). sFRP surface localization is reported as mean of the total HA-sFRP fluorescence, and Halo-WNT3A surface localization is reported as fold change relative to cells treated with only Halo-WNT3A (“no sFRP” condition). Mean±SD are reported for each treatment (n=17 biological replicates per group); (*) denotes statistical significance using a two-tailed t test and with a threshold of α=0.05 (top) or a Bonferroni-corrected threshold of α=0.0167 (bottom). **(E)** (Top) Halo-WNT3A senders cocultured with wild-type NIH 3T3 cells were both induced with 4-OHT and treated with HA-sFRP for 24 hours, then fixed and stained under non-permeabilizing conditions. (Bottom) Representative slices of confocal Z-series collected for cells treated as described. **(F)** Image analysis pipeline for Wnt sender cocultures, shown for a representative Z-slice. **(G)** Quantification of HA-sFRP and Halo-WNT3A surface localization in cells treated as in panel (A). sFRP surface localization is reported as mean of the total HA-sFRP fluorescence, and Halo-WNT3A surface localization as fold change relative to “no sFRP” condition is reported separately for Halo-WNT3A senders (“senders”) and non-Halo-WNT3A senders (“receivers”). Mean±SD are reported for each treatment (n=5 biological replicates per group); (*) denotes statistical significance using a two-tailed t test with a Bonferroni-corrected threshold of α=0.0167. (n.s.) denotes not significant.

In contrast, when WNT3A was supplied by co-cultured sender cells, sFRP3 did not significantly increase Halo-WNT3A abundance on cell surfaces, whereas Crescent still depleted Halo-WNT3A from the surface (**Fig. 2E-G**). In fact, Halo-WNT3A produced by senders cocultured with receivers was readily retained by the cell surface, without assistance from sFRP. This behavior is consistent with our previous finding that cell surface binders can solubilize lipid-modified Hedgehog through multiple molecular interactions (*50, 51*), and suggests that newly secreted Wnt can similarly engage surface molecules immediately. By contrast, because lipid-modified Wnt is poorly soluble in aqueous environments, media-supplied Wnt is likely associated with soluble proteins that shield its lipid moiety and reduce its interaction with cell surfaces, such as serum afamin (*52*–*54*).

Therefore, agonistic effects of sFRP appear to be correlated with enhanced surface capture of Wnt, whereas antagonistic effects could be due to depletion of Wnt from cell surface and/or ligand sequestration from receptors.

### Wnt surface enrichment alone is not sufficient to enhance signaling potency

Next, we asked if the different activities between sFRP3 and Crescent were primarily attributed to potential differences in surface affinities. All sFRPs contain a C-terminal Netrin-like (NTR) domain with positively charged residues that have been proposed to interact with negatively charged heparan sulfate on the cell surface (*44, 48, 55, 56*). AlphaFold3-predicted structures revealed positively charged surface residues on the NTR domains of both sFRP3 and Crescent, which in sFRP3 have been reported to mediate heparan sulfate interactions (**Fig. 3A**) (*56, 57*). We confirmed that the surface enrichment of WNT3A by sFRP3 required heparan sulfate, but was independent of Fzd receptors (**Fig. S5A-C**) (*58*). Further sequence alignment of this region revealed fewer positively charged residues in Crescent compared to sFRP3, consistent with their different degrees of surface association (**Fig. 3B**).

**Figure 3.**
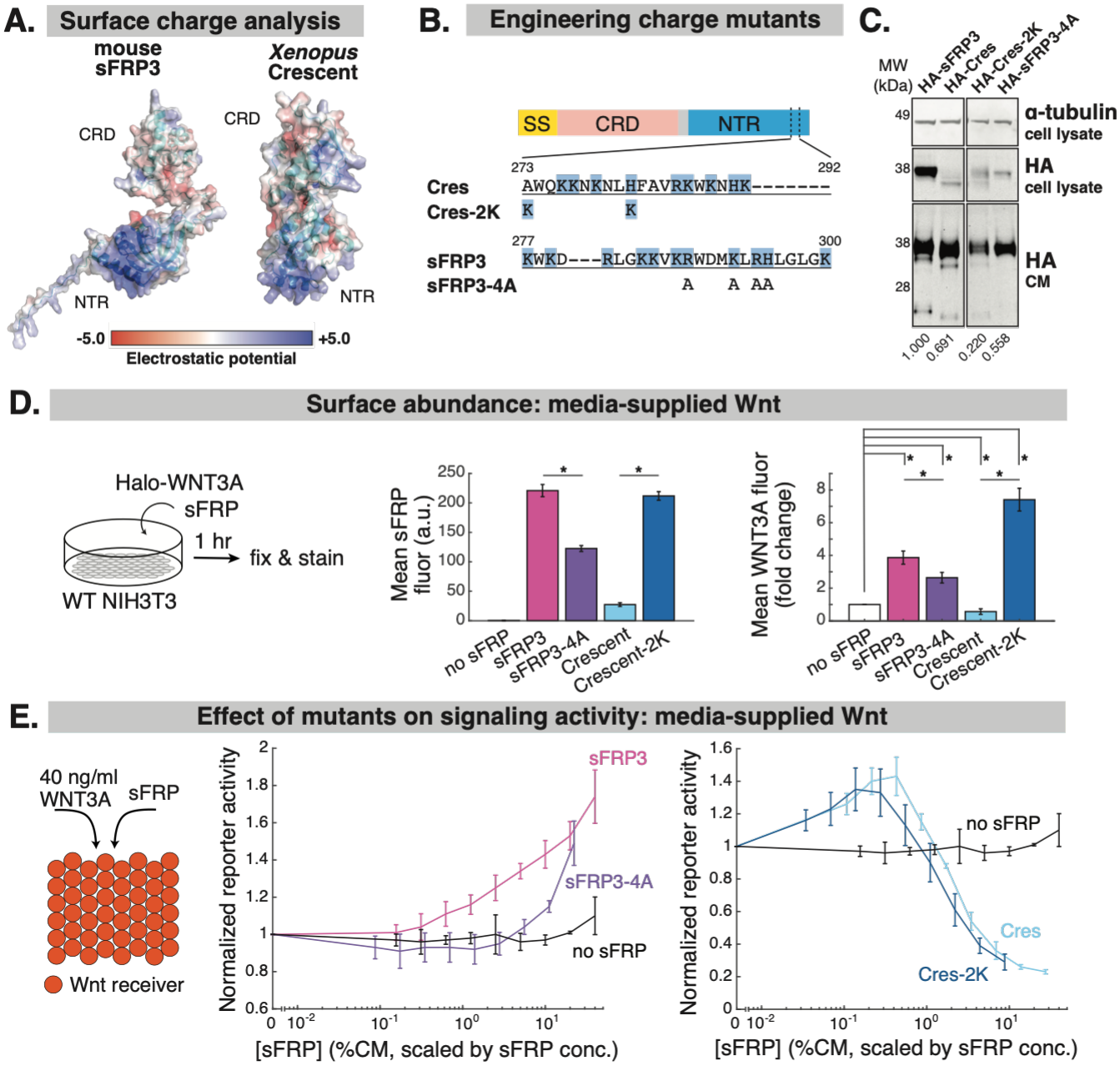
Enhanced surface localization of WNT3A alone is not sufficient to promote signaling potency. **(A)** Electrostatic surface potential of SFRP3 and Crescent structures predicted using AlphaFold 3. Blue regions in the NTR domain of both proteins indicate a conserved positively charged face. **(B)** Sequence alignment of the lysine-rich region in the NTR domains of *Xenopus* Crescent and mouse SFRP3. Positively charged residues are highlighted in blue. Amino acid substitutions made in surface localization mutants (Cres-2K, SFRP3-4A) are indicated under each wild-type sequence. **(C)** Expression of HA-tagged wild-type sFRPs and surface localization mutants from sFRP sender cell lines. HA-sFRP concentration detected in the conditioned media relative to HA-SFRP3 senders is listed below each lane. **(D)** Mean HA-sFRP and fold change Halo-WNT3A surface localization in cells treated with sFRP3 and Crescent surface localization mutants, as described previously (**Fig. 2B**). Based on measurements in panel (C), sFRP3 was diluted 3:5 with wild-type conditioned media to match the concentration of sFRP3-4A, and Crescent was diluted 1:3 to match Crescent-2K. Mean±SD are reported for each treatment (n=6 biological replicates per group); (*) denotes statistical significance using a two-tailed t test with a Bonferroni-corrected threshold of α=0.025 (left) or α=0.0083 (right). (n.s.) denotes not significant. **(E)** Reporter activity in Wnt receivers treated with 40 ng/ml recombinant WNT3A and titrated conditioned media from surface localization sFRP mutants. [sFRP] across conditions is scaled by the relative concentrations produced by each sender cell line, as measured in panel (C). Mean reporter activity normalized to “no sFRP” condition is reported as mean±SD (n=3 biological replicates per group).

We thus asked if altering the surface charge of the NTR domains of sFRP3 and Crescent, thereby potentially modulating their interactions with heparan sulfate, was sufficient to switch their activities. Substituting four H/L/K with alanine in sFRP3 dramatically reduced its surface association (sFRP3-4A), and introducing two lysine substitutions into the Crescent NTR domain enhanced its surface association (Crescent-2K) (**Fig. 3B-D**) (*56*). Halo-WNT3A surface enrichment closely mirrored that of the corresponding sFRP variants (**Fig. 3D**). However, these changes in surface enrichment were insufficient to reverse their signaling activities: sFRP3-4A remained agonistic, whereas Crescent-2K remained antagonistic (**Fig. 3E**).

Therefore, although surface enrichment contributes to sFRP activities, it is not sufficient to determine whether an sFRP functions as a Wnt agonist or antagonist.

### Wnt release from sFRPs on the surface regulates its signaling potency

To understand why surface enrichment alone was not sufficient to convey agonistic activity, we examined surface localization of Halo-WNT3A and HA-sFRPs by confocal microscopy (**Fig. 4A-B)**. Although sFRP3 and Crescent-2K enriched similar amounts of Halo-WNT3A on the surface, Halo-WNT3A showed significantly greater co-localization with Crescent-2K than with sFRP3 (**Fig. 4C**). This suggests that Crescent-2K keeps Halo-WNT3A away from receptors to prevent signaling activation, whereas sFRP3 releases WNT3A more efficiently after the complexes are recruited to the cell surface.

**Figure 4.**
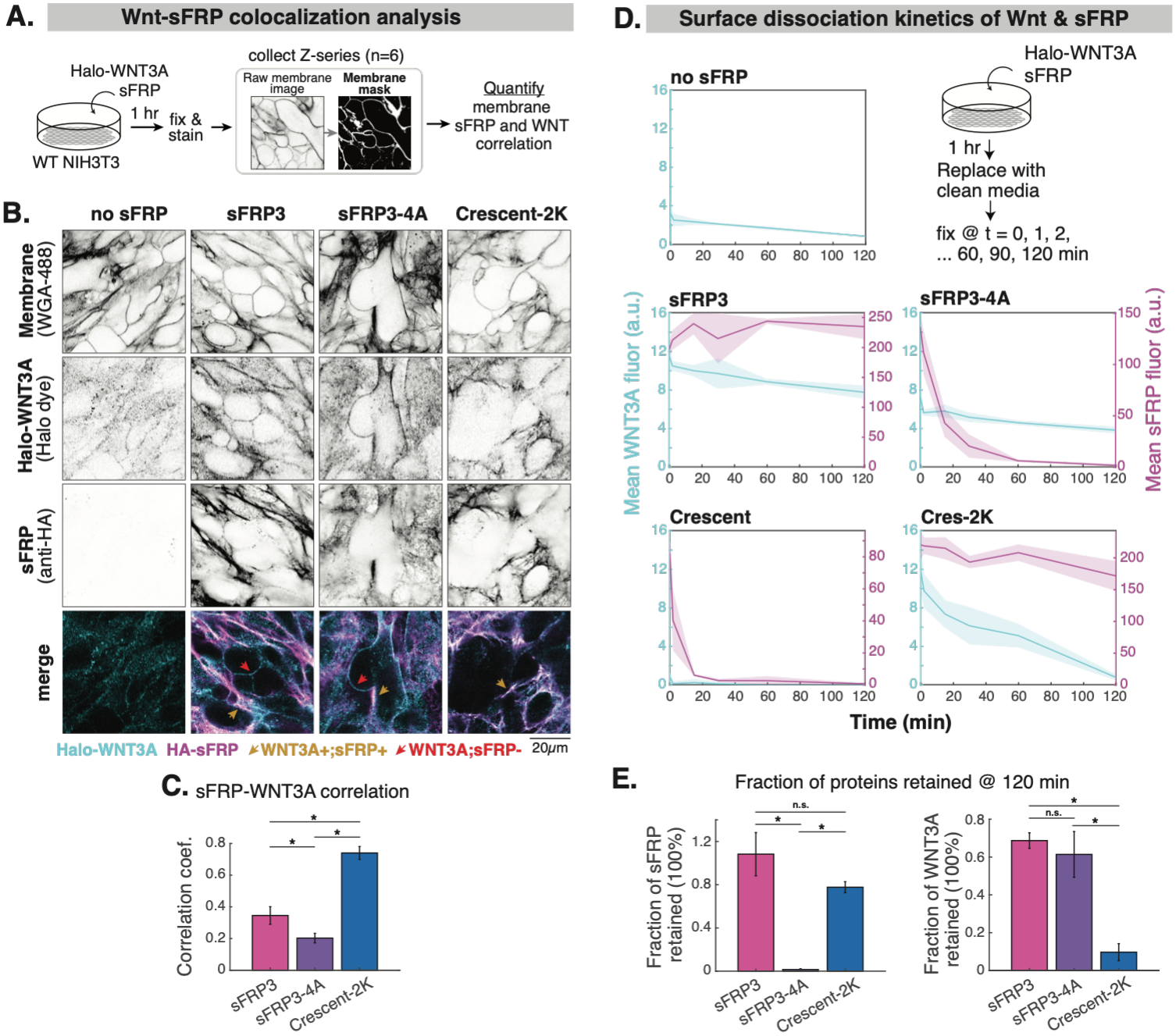
Agonistic activity requires the release of WNT3A from sFRP onto the cell surface. **(A)** Treatment protocol and image analysis pipeline for confocal microscopy of wild-type NIH 3T3 cells treated with HA-sFRP and Halo-WNT3A conditioned media, shown for a representative Z-slice. **(B)** Representative slices from confocal Z-series collected for cells treated as described in panel (A). Yellow arrows indicate regions with high sFRP and WNT3A surface localization, and red arrows indicate regions with high WNT3A surface localization only. **(C)** Quantification of linear correlation between sFRP and WNT3A on the membrane. For each confocal Z-series, Pearson correlation coefficient between sFRP and WNT3A was computed for all membrane pixels. Mean±SD is reported for each treatment (n=6 biological replicates per group); (*) denotes statistical significance using a two-tailed t test with a Bonferroni-corrected threshold of α=0.0167. **(D)** Quantification of HA-sFRP and Halo-WNT3A cell surface dissociation in cells treated for 1 hour, then fixed at different time intervals after washout with clean media containing no HA-sFRP or Halo-WNT3A. sFRP and Halo-WNT3A surface localization are both reported as mean of the total fluorescence. Mean±SD are reported for each treatment (n=3 biological replicates per group). **(E)** Fraction of sFRP and WNT3A retained on cell surfaces at t = 120 min after washout, relative to t = 0 min. Mean±SD are reported for each treatment (n=5 biological replicates per group); (*) denotes statistical significance using a two-tailed t test with a Bonferroni-corrected threshold of α=0.0167. (n.s.) denotes not significant.

To test whether Crescent-2K and sFRP3 release WNT3A at different rates on the surface, we pre-incubated cells with media containing both Halo-WNT3A and HA-sFRPs, and then replaced with media free of both proteins to track their surface dissociation kinetics (**Fig. 4D-E**). Halo-WNT3A dissociation kinetics followed that of Crescent-2K, and dropped to the baseline level after 2 hours, suggesting a stable WNT3A-Crescent-2K complex. In contrast, Halo-WNT3A remained extremely stable under the sFRP3 and sFRP3-4A conditions, even though sFRP3-4A dissociated from the cell surface quickly. This result further supported that Crescent and Crescent-2K form more stable complexes with WNT3A, sequestering it away from receptors.

Therefore, the net effect of surface enrichment and ligand sequestration dictates the amount of surface ligands available for signaling. When Wnt is supplied through the non-surface compartment, the strong surface enrichment by sFRP3 offsets ligand sequestration, leading to a net gain of signaling-available ligands on the cell surface. In contrast, when Wnt is supplied by sender cells in coculture, the recapture of Wnt that escapes the surface by sFRP3 constitutes a minor fraction of total surface Wnt and does not offset the effect of ligand sequestration, leading to signal inhibition. In contrast, Crescent both strongly sequesters Wnt and depletes it from the cell surface, leading to strong inhibition regardless of the Wnt source. Notably, in the sender-receiver coculture assay, each receiver cell was positioned near at least one sender cell, favoring direct retention of sender-derived Wnt at the receiver-cell surface over recapture of Wnt that has escaped from the surface. In natural tissues, where receiver cells may be farther from Wnt-producing cells, recapture could potentially have a larger impact on signaling, shifting the function of sFRPs in those contexts.

### A unique interdomain disulfide bond drives the functional divergence of Crescent

To identify the structural differences that drive the functional divergence between sFRP3 and Crescent, we compared predicted structures of the two proteins. The CRD domains of sFRP1-5 all contain 10 cysteine residues at homologous positions, forming a highly conserved pattern of intradomain disulfide bonds (*59, 60*). However, Crescent subfamily proteins contain an additional cysteine residue between the conserved 8th and 9th cysteines in the CRD (*60*). Crystal structures of *Xenopus* Sizzled, a member of the Crescent subfamily, showed that this additional cysteine forms an interdomain disulfide bond with a cysteine in the NTR domain, but the functional contribution of this disulfide bond remains unclear (*61, 62*). Alphafold 3 predictions of Crescent structure revealed a similar interdomain disulfide bond in close proximity to the site homologous to the Wnt palmitoleate-binding site in Fzd, suggesting a potential role in ligand binding (**Fig. 5A-B**) (*57, 63, 64*).

**Figure 5.**
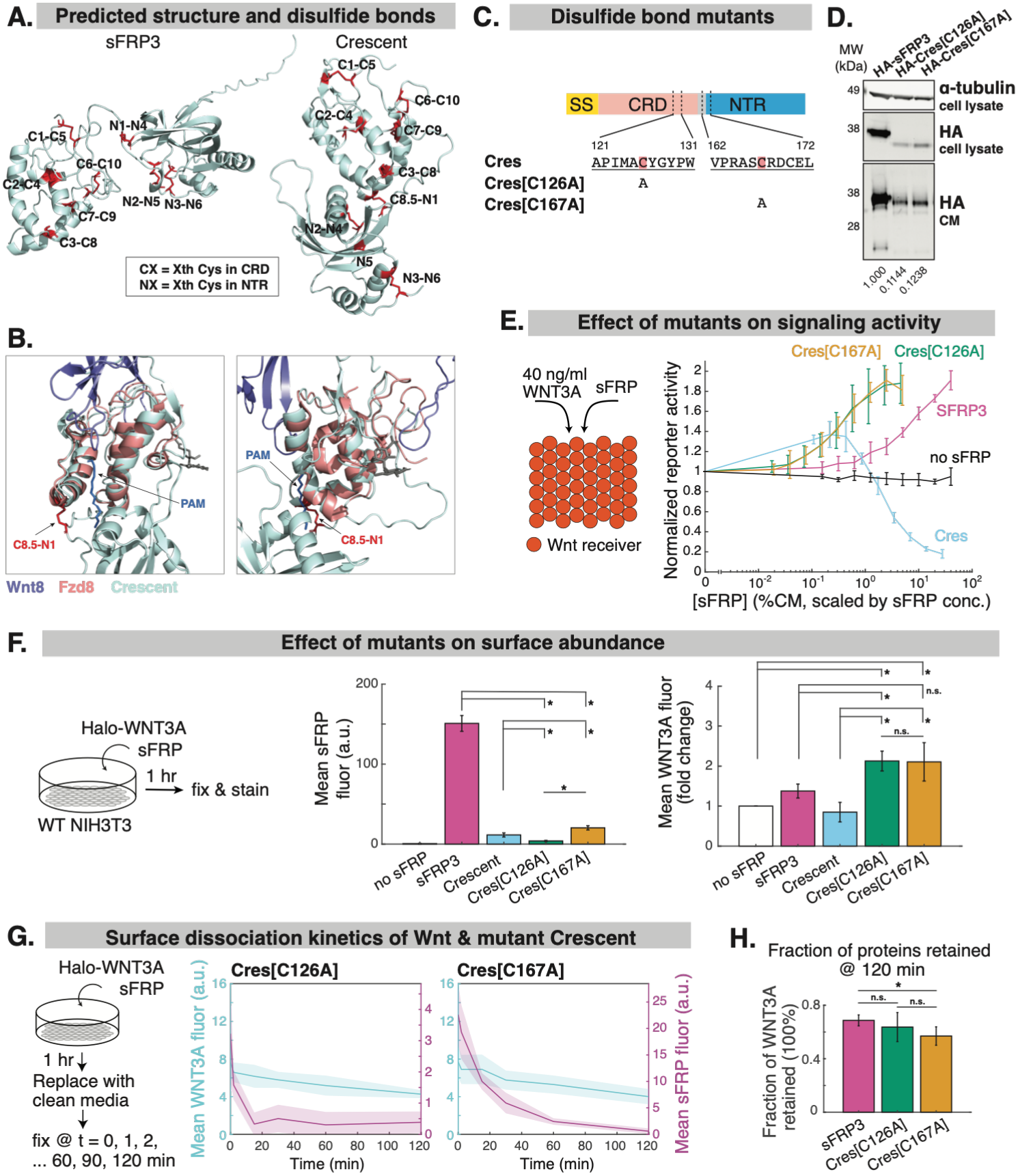
Removing the interdomain disulfide bond of Crescent leads to sFRP3-like activity. **(A)** AlphaFold 3 predictions of sFRP3 and Crescent structure, with cysteine residues in red and labeled by the order they appear in the amino acid sequence. Cysteine residues that form a disulfide bond are labeled together. **(B)** Structure alignment of CRD domains in solved *Xenopus* Wnt8 (violet) in complex with Fzd8 CRD (pink) (*63*), and AlphaFold 3 prediction of *Xenopus* Crescent structure (pale cyan) (RMSD = 1.070). Aligned structures are rotated 90 degrees along the vertical axis between the two images. Predicted interdomain disulfide bond in Crescent (red) and palmitoleate modification on Wnt8 (dark blue) are indicated. **(C)** *Xenopus* Crescent amino acid sequence, with cysteine residues that participate in a putative interdomain disulfide bond highlighted in red. Amino acid substitutions made in cysteine mutants (Cres[C126A], Cres[C167A]) are indicated. **(D)** Expression of HA-tagged wild-type sFRPs and Crescent cysteine mutants from sFRP sender cell lines. HA-sFRP concentration detected in the conditioned media relative to HA-sFRP3 senders is listed below each lane. **(E)** Reporter activity in Wnt receivers treated with 40 ng/ml recombinant WNT3A and titrated conditioned media from Crescent cysteine mutants. [sFRP] across conditions is scaled by the relative concentrations produced by each sender cell line, as measured in panel (D). Mean reporter activity normalized to “no sFRP” condition is reported as mean±SD (n=3 biological replicates per group). **(F)** Mean HA-sFRP and fold change Halo-WNT3A surface localization in cells treated with Crescent cysteine mutants, as described previously (**Fig. 2B**). Protein concentrations were normalized across conditions by diluting sFRP3 1:10 and Crescent 1:6.5 with wild-type conditioned media, based on panel (D). Mean±SD are reported for each treatment (n=6 biological replicates per group); (*) denotes statistical significance using a two-tailed t test with a Bonferroni-corrected threshold of α=0.01 (*left*) or α=0.0071 (*right*). (n.s.) denotes not significant. **(G)** Quantification of HA-sFRP and Halo-WNT3A cell surface dissociation after washout in cells treated as described previously (**Fig. 4D**). Mean±SD are reported for each treatment (n=3 biological replicates per group). **(H)** Fraction of sFRP and WNT3A retained on cell surfaces at t = 120 min after washout, relative to t = 0 min. Mean±SD are reported for each treatment (n=5 biological replicates per group); (*) denotes statistical significance using a two-tailed t test with a Bonferroni-corrected threshold of α=0.0167. (n.s.) denotes not significant.

Removing this interdomain disulfide bond made Crescent behave similarly to sFRP3 (**Fig. 5C-F**). We removed this disulfide bond by substituting either the additional cysteine in the CRD (Crescent[C126A]) or the cysteine in the NTR that is thought to be involved (Crescent[C167A]) with alanine (**Fig. 5C-D**) (*60*). Substitution of either cysteine converted Crescent activities from antagonistic to agonistic for media-supplied WNT3A (**Fig. 5E**). Consistent with their signaling activity, both mutants significantly enriched surface Halo-WNT3A relative to cells treated with no sFRP or wild-type Crescent (**Fig. 5F**).

Importantly, these mutations appeared to primarily affect binding of Crescent to WNT3A but not to the cell surface. Compared to wild-type Crescent, both mutants showed minimal alteration in their surface association, even though both mutants drastically enhanced WNT3A surface localization (**Fig. 5F**). Consistent with the equilibrium measurements, these Crescent mutants dissociated from the cell surface rapidly in the washout experiment, comparable to the wild-type Crescent **(Figs. 4E, 5G)**. In contrast, under these conditions, Halo-WNT3A was remarkably stable and remained on the surface at levels comparable to cells treated with sFRP3 after 2 hours of washout (**Figs. 5G-H, 4E-F**). Thus, the evolutionarily divergent disulfide bond drives functional divergence of Crescent from the rest of the sFRP family proteins, likely by stabilizing Wnt-Crescent interactions.

### A two-compartment kinetic model unifies the paralog-, context-, and concentration-dependent sFRP behaviors

Finally, we constructed a minimal kinetic model to test whether the balance between surface enrichment and ligand sequestration is sufficient to explain the paralog-, context-, and concentration-dependent activities of sFRPs. The model describes interactions among Wnt, Fzd, sFRP, together with their exchange between a cell surface compartment and a non-surface compartment (**Fig. 6A, Table S2**). Different Wnt sources were represented as continuous Wnt production in either compartment. To make the model as general as possible, we assumed that sFRP-Wnt binding kinetics were identical in both compartments, and that free sFRP and sFRP-Wnt complex had identical surface interaction kinetics, primarily driven by sFRP binding to the surface. We modeled sender-derived Wnt as being produced directly into this compartment, whereas Wnt supplied through the medium entered the surface compartment slowly in the absence of sFRP, consistent with our experimental observations (**Fig. 2D, G**). Although culture medium represents a simplified non-surface environment, this distinction may also apply in tissues, where Wnt leaves the cell surface, moves through the extracellular space, and must re-enter receptor-containing cell surfaces to signal at a distance.

**Figure 6.**
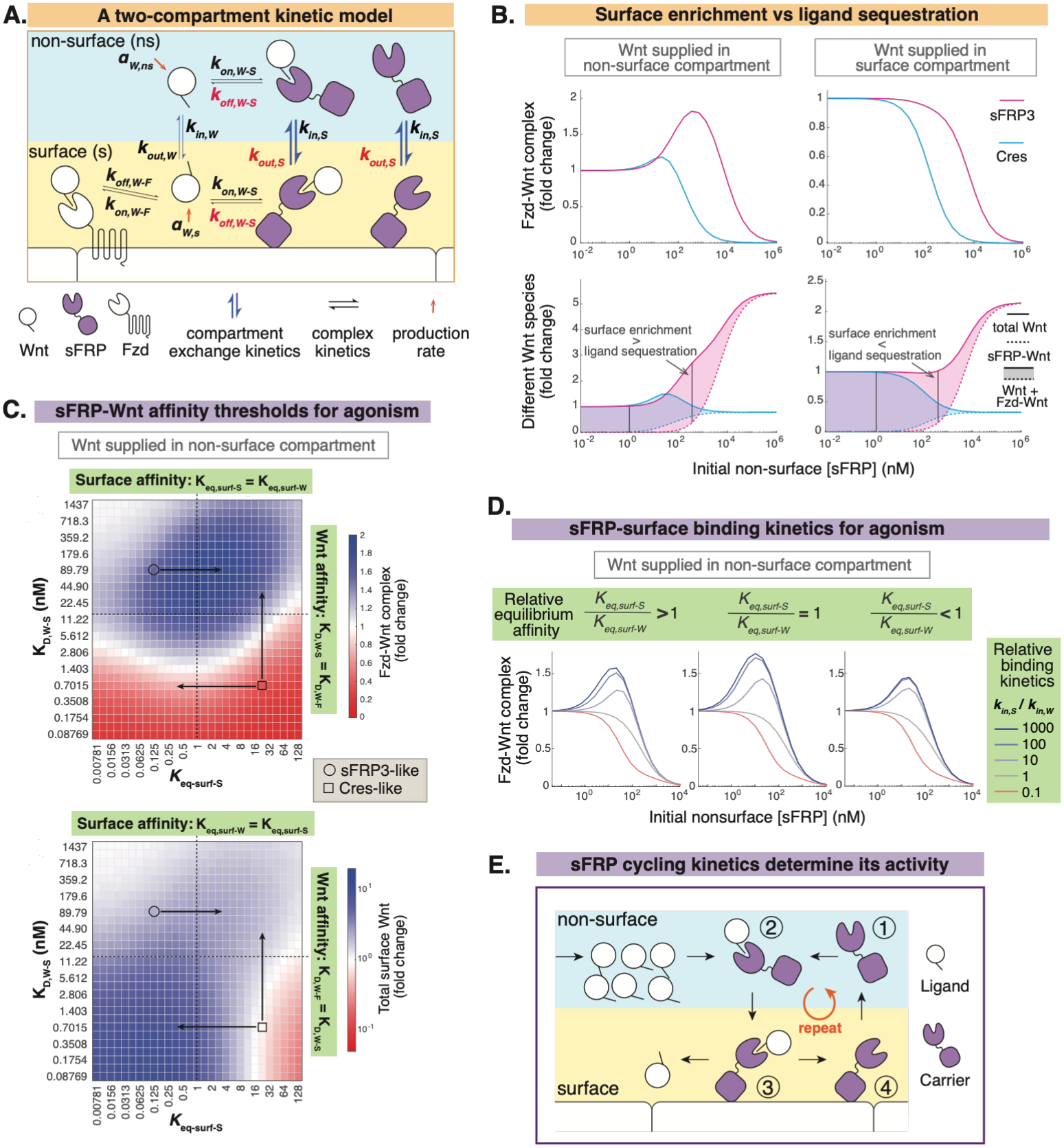
A minimal kinetic flux model recapitulates sFRP behaviors. **(A)** A mathematical model of sFRP modulation of Wnt signaling activity. **(B)** Simulated sFRP effect on the concentration of various Wnt species on the cell surface at steady state, across a range of media sFRP concentrations. Wnt was either supplied in the non-surface compartment (*α*_*W,ns*_ > 0; *α*_*W,s*_ = 0) (*left*) or surface compartment (*α*_*W,ns*_ = 0; *α*_*W,s*_ > 0) (*right*). [Fzd-Wnt complex] was normalized to “no sFRP” condition. The concentration difference between total surface [Wnt] (*solid line*) and surface [sFRP-Wnt] complex (*dashed line*) represents surface [Wnt] that is signaling competent (*shaded region*). Parameter sets corresponding to sFRP3 and Crescent were selected based on experimental measurements and published data. **(C-D)** Parameter scan to define requirements for sFRP agonistic activity, when both Wnt and sFRP are produced in the non-surface compartment, with an initial sFRP concentration of 20.9 nM. Concentrations of all Wnt species at the cell surface at “equilibrium” were normalized to their corresponding concentrations under the “no sFRP” condition. **(C)** Two-parameter scan over sFRP-Wnt affinity (*K*_*D,W-S*_) and sFRP-surface affinity (*K*_*eq,surf-S*_), where *k*_*on,W-S*_ and *k*_*in,S*_ were fixed while *k*_*off,W-S*_ and *k*_*out,S*_ were varied. Parameter sets that qualitatively match sFRP3 (“sFRP3-like”) and Crescent (“Crescent-like”) behavior are marked (○,□), with arrows indicating expected behavior of sFRP mutants. **(D)** Varying sFRP-surface interaction kinetics, while fixing sFRP-surface affinity. sFRP-surface association rate constant (*k*_*in,S*_) was varied from 1000×-0.1× Wnt-surface association rate constant (*k*_*in,W*_), which was set to 0.0005 min^-1^. *k*_*out,S*_ was varied alongside *k*_*in,S*_, such that sFRP-surface affinity was fixed within each set of plots. For each set of plots, sFRP-surface affinity was set stronger than Wnt-surface affinity (*K*_*eq,surf-S*_ = 0.1×*K*_*eq,surf-W*_), equal to Wnt-surface affinity (*K*_*eq,surf-S*_ = *K*_*eq,surf-W*_), or weaker than Wnt-surface affinity (*K*_*eq,surf-S*_ = 10×*K*_*eq,surf-W*_) (*left* to *right*). **(E)** Hypothesized mechanism by which sFRP cycling kinetics determine Wnt flux into the surface compartment. Continuous non-surface Wnt production, combined with slow movement of Wnt alone between compartments, leads to excess non-surface Wnt. Under these conditions, sFRPs repeatedly cycle between states of (1) entering the non-surface compartment, (2) capturing non-surface Wnt, (3) entering the surface compartment, and (4) releasing Wnt before exiting the surface.

We first asked whether this minimal model was sufficient to recapitulate the wide range of natural sFRP activities. To represent different sFRPs that match our experimental observations, we set Crescent to have lower surface affinity and higher Wnt affinity than sFRP3. In particular, Crescent-surface dissociation rate constant (*k*_*out,S*_), relative sFRP3 vs. Crescent surface affinities (*K*_*eq,surf-S*_), and relative sFRP3 vs. Crescent surface association rate constants (*k*_*in,S*_) were estimated directly from experimental measurements (**Figs. 3C, 4D, 5F, Table S3**). Additional parameters were chosen based on published measurements for other sFRPs (sFRP3-Wnt, Crescent-Wnt binding kinetics) (**Table S3**) (*65*). These parameter sets reproduced the range of sFRP3 and Crescent behaviors observed experimentally (**Fig. 6B**). When Wnt was supplied through the non-surface compartment, sFRP3 acted as a strong agonist at low concentrations, whereas within the same concentration range, Crescent strongly suppressed signaling. In contrast, when Wnt was supplied within the surface compartment, both sFRP3 and Crescent acted as antagonists irrespective of their concentration.

The simulation also supports a key conclusion from the experiments: the total amount of Wnt on the surface is not sufficient to determine the effect of sFRPs on Wnt signaling activity; instead, the balance between surface enrichment and ligand sequestration dictates Wnt activity. Because surface Wnt can either remain sequestered in sFRP-Wnt complexes or become available for receptor binding, agonism emerges only when the gain in receptor-accessible surface Wnt (including both “free” and “Fzd-bound” Wnt) exceeds sequestration by sFRP (**Fig. 6B**). This is consistent with our observations that sFRP3 inhibits WNT3A activity from cocultured senders, despite mildly increasing total surface WNT3A. Thus, a minimal model based on surface exchange and Wnt release explains how sFRPs switch between agonistic and antagonistic activities across sFRP paralogs, concentrations, and sources of Wnt.

### Kinetics of sFRP cycling through distinct states, not equilibrium affinity, determine its activity

To identify the parameter regime that supports sFRP agonistic activity, we scanned the affinities of sFRP for the cell surface (*K*_*eq,surf-S*_) and for Wnt (*K*_*D,W-S*_), in simulations in which Wnt was supplied through the non-surface compartment. Specifically, we fixed the association rate constants while varying the two corresponding dissociation rate constants, namely the rates at which sFRP dissociates from the cell surface (*k*_*out,S*_) or from Wnt (*k*_*off,W-S*_). We found that agonism required sufficiently unstable association between sFRP and Wnt. Below a threshold of Wnt affinity, the model transitioned sharply from agonism to antagonism, because persistent sFRP-Wnt complexes sequestered Wnt and limited its binding to Fzd receptors (**Fig. 6C**). Accordingly, reducing Wnt affinity converted a strongly antagonistic Crescent-like protein into an agonist, consistent with our Crescent disulfide mutants (**Fig. 5E**). In contrast, varying sFRP surface affinity alone had a substantially weaker effect on the antagonistic or agonistic activities. Crescent-like and sFRP3-like proteins maintained their respective antagonistic or agonistic functions across a wide range of surface affinities, consistent with our surface-charge mutants of Crescent and sFRP3 (**Figs. 6C, 3E**). Although sFRP agonism did not appear to require a strict threshold in equilibrium surface affinity (*K*_*eq,surf-S*_), it depended critically on the kinetics of sFRP entering and leaving the surface compartment (*k*_*in,S*_, *k*_*out,S*_). To distinguish the effect of equilibrium affinity from those of binding kinetics, we fixed the Wnt-surface association and dissociation rate constants, and varied the corresponding sFRP parameters relative to those of Wnt. Strikingly, sFRP enhanced Wnt signaling activity when its equilibrium surface affinity (*K*_*eq,surf-S*_) was either greater or less than that of Wnt (*K*_*eq,surf-W*_) (**Fig. 6D**). By contrast, at a fixed equilibrium surface affinity, faster sFRP exchange kinetics between the two compartments produced progressively stronger agonism, whereas agonism was lost when sFRP exchange became slower than that of Wnt alone (**Fig. 6D**). This kinetic dependence persisted across a broad range of sFRP-Wnt and sFRP-surface affinities (**Fig. S6**). This kinetic dependence, rather than affinity dependence, explains why sFRP3-4A, Crescent[C126A], and Crescent[C167A] can enrich media-supplied Wnt at the cell surface and enhance Wnt signaling, despite their transient surface interactions and substantially lower surface affinities than sFRP3 (**Figs. 3, 5**).

The experimental and modeling results reveal an unexpected dynamic picture of sFRP-mediated Wnt partitioning: sFRP captures Wnt in the non-surface compartment, docks at the cell surface, releases Wnt into a relatively stable surface reservoir, and then dissociates from the surface to initiate another transport cycle (**Fig. 6E**). The capability of sFRP to increase signaling-competent Wnt on the surface critically depends on its cycling kinetics through the four distinct states. The biophysical parameters that dictate sFRP cycling kinetics are its binding affinity for Wnt and binding kinetics for the cell surface, rather than by the equilibrium abundance of sFRP at the cell surface. Therefore, even an sFRP with low equilibrium surface affinity can still enrich signaling-competent Wnt on the surface, if it cycles through surface interactions more rapidly than Wnt and binds Wnt transiently enough to prevent persistent ligand sequestration. Moreover, the directionality of the Wnt kinetic flux arises from both the location of the Wnt source and the stability of Wnt in the surface compartment. Together, these findings establish a novel kinetic principle for how extracellular carrier proteins modulate ligand partitioning and signaling potency, providing a quantitative framework for engineering synthetic proteins that control cell-cell communication.

## Discussion

Extracellular carrier proteins are often viewed to either solely promote or inhibit the signaling activity of the ligands they bind. Our findings show that these opposing activities can co-exist within the same protein and vary among closely related proteins. This regulatory complexity arises from a balance between two separate functions: enrichment of ligand at the cell surface and sequestration of ligand away from receptors. sFRPs enhance canonical Wnt signaling when surface enrichment outweighs ligand sequestration, and inhibit signaling when ligand sequestration becomes dominant. Evolutionary sequence divergence among sFRP paralogs can independently tune the kinetics of cell-surface interaction and ligand binding, thereby shifting the balance between agonistic and antagonistic activity. This framework explains how sFRP activity can vary across paralogs, concentrations, and modes of Wnt delivery, potentially reconciling the apparently divergent agonist and antagonist phenotypes observed across tissue contexts *in vivo* (*23*–*38*).

Unexpectedly, we found that sFRP activities are dictated by its capability to dynamically cycle through surface-bound vs. surface-unbound and ligand-bound vs. ligand-unbound states, rather than equilibrium affinities alone. When Wnt is supplied through the non-surface compartment, faster sFRP kinetics lead to increased surface enrichment of Wnt that is not bound to sFRP and is thus signaling competent. Notably, our model suggests that sFRPs can enrich Wnt from the non-surface compartment to the cell surface without requiring accelerated ligand dissociation upon surface binding. This relaxes the assumption that was previously proposed for IGF binding proteins (IGFBPs) to enhance IGF signaling activity, and thus represents a more generalizable model (*3, 5, 13*). Future studies are needed to identify the surface binding partners that interact with sFRP and that stabilize Wnt after its release from sFRPs, with heparan-sulfate-modified proteins as potential candidates (*44, 48, 55, 56, 66*).

We further identified an evolutionarily divergent disulfide bond as a potential mechanism for functional diversification among sFRP family members. Disulfide bonds are generally highly conserved among homologs and are often considered essential for the structure and function of extracellular proteins (*67*). Although non-conserved disulfide bonds among homologous proteins or protein domains have been reported, the functional consequences remain poorly understood (*68, 69*). Our discovery provides a concrete example where evolutionary changes in disulfide bond patterns lead to distinct protein functions. It would be interesting to investigate whether similar changes drive functional divergence among other extracellular protein families.

Finally, our results indicate that the efficiency with which secreted ligands access and re-access the receptor-rich cell-surface compartment critically controls their signaling potency. Escape from the cell surface could lead to ligand dilution or sequestration by carrier proteins that do not themselves interact with the cell surface, thereby imposing a kinetic barrier for ligands to re-enter the surface compartment. Some signaling ligands, such as Hedgehog, possess a cholesterol modification that tethers them to the cell surface, thus enhancing signaling potency (*51, 70*). Other ligand families, such as Wnt and other morphogens or growth factors, may require extracellular carriers that engage with the cell surface to regulate surface partitioning. The regulatory principles of carrier proteins revealed here may be especially important in diverse biological contexts where a fluid-tissue interface is present, including but not limited to the early zebrafish embryo, the peripodial space of the *Drosophila* imaginal disc, the mammalian amnion, circulatory perfusion into tissues, lymphatic vessels, and adult interstitial spaces (*71*–*76*). Growing evidence for long-range, inter-organ communication by signaling ligands further raises the question of how ligand re-entry from circulation into target tissues is regulated (*3, 77*). Therefore, our study provides a framework for investigating how natural carriers control ligand return to tissue surfaces and whether synthetic carriers can be engineered to recruit a wide range of molecules to tissues of interest.

## Acknowledgments

We would like to thank the flow cytometry core facility (Whitehead Institute) and the W.M. Keck Innovation Center (Whitehead Institute), for providing access to their instruments. We would also like to thank Dr. Vanhollebeke from the Université libre de Bruxelles (ULB, Belgium) for kindly gifting us the Fzd-null HEK293T cell line. This work was supported by National Institute of Health grants DP2HD108777 (PL), R00HD087532 (PL), Allen Family Philanthropies (PL), MathWorks Graduate Fellowship (AC), 1K99GM151487 (GS) and Jane Coffin Childs Fund Postdoctoral Fellowship (GS).

## Author contributions

A.C. and P.L. conceptualized the project. A.C. performed all the experiments and data analysis, with technical support from G.S. The manuscript was written by A.C. and P.L., with input from G.S.

