## Supplementary Materials for "Kinetic tuning of sFRP-family extracellular carriers diversifies their regulation of Wnt signaling"

* lead contact: pli@wi.mit.edu


**The PDF file includes:**

Materials and Methods
Supplementary Text
Supplementary Figures S1-S6
Supplementary Tables S1-S6

### Methods

#### Cell culture and reagents

NIH 3T3 cells were obtained from ATCC (CRL-1658). All the subsequent cell lines were derived from the parental NIH 3T3 cells. All cells were cultured in DMEM supplemented with 10% Calf Serum (ThermoFisher/Hyclone, #SH30087), 1x Pen/Strep/Glutamine (Gibco, #10378-016), and 1mM Sodium Pyruvate (Gibco, #11360070). Fzd-null HEK293T cells were a gift from Dr. Benoît Vanhollebeke (ULB, Belgium) (*58*). Wild-type and Fzd-null HEK293T cells were cultured in DMEM supplemented with 10% Tet-System approved Fetal Bovine Serum (Takara, #631101) and 1x Pen/Strep/Glutamine (Gibco, #10378-016). To reduce observed variation in the level of SpCas9-2A-GFP expressed in the Fzd-null HEK293T cell line, these cells were sorted for low GFP expression. For regular cell line maintenance, cells were passaged every 3 days at 1:10 or every 4 days at 1:20.

#### DNA constructs

All transgenes were cloned into the PiggyBac transposon system (System Biosciences), which allows more efficient genomic integration of multiple vectors simultaneously. To control human WNT3A expression in an inducible fashion, a mutant estrogen receptor was fused to GAL4 (ERT2-GAL4), which enables the activation of the UAS promoter by adding (Z)4-Hydroxytamoxifen (4-OHT, Sigma, #H7904) (*78*). To report the intracellular signal activity, a transcription-based reporter was created by using 12 tandem copies of TCF binding sequences (12×TCF) (*47*) and a minimal CMV promoter to control the expression of H2B-mCherry (Figure 1b, Extended Data Figure 1a). Mouse sFRPs with an N-terminal HA tag were constitutively expressed under an EF1a promoter. See also **Table S1** for a list of all constructs.

#### Engineering stable cell lines

All constructs were transfected into cells facilitated by PiggyBac transposase and Lipofectamine LTX (ThermoFisher, #15338100). Cells stably integrated with the corresponding constructs were selected and enriched with the following antibiotics: Hygromycin (InvivoGen, #ant-hg, 300 µg/ml) and Blasticidin (InvivoGen, #ant-bl, 10 µg/ml). In cases where two different constructs were co-transfected simultaneously, a sequential antibiotic selection procedure (alternating between the two antibiotics every 2-3 days) was used to enrich a double-positive polyclonal population. Due to the randomness of the PiggyBac-based genomic integration, multiple monoclonal populations for each cell line were selected via FACS using co-expressed fluorescent markers, carefully characterized and compared, and clones with representative behaviors were chosen for further experiments.

#### Recombinant proteins and chemicals

Palmitoylated recombinant mouse Wnt-3a (R&D, #1324-WN) was dissolved in 1x Dulbecco PBS with 1% BSA. Chiron (Tocris, #4423) was dissolved in DMSO at 10 mM and used to directly inhibit GSK-3β to activate canonical Wnt signaling activity, with a working concentration of 5 µM. 4-OHT was dissolved in DMSO at 250 µM and used to induce WNT3A production in sender cells, with a working concentration of 250 nM.

#### Conditioned media generation & titration

Human WNT3A and Halo-WNT3A conditioned media were prepared by inducing confluent Wnt sender cells in a 6-cm petri dish (5 mL media) with 4-OHT for 48 hours. The resulting conditioned media was diluted with standard culture media to the desired concentration for Wnt activity and surface localization assays. sFRP conditioned media was collected from sFRP sender cells plated at 10% confluence in a 6-well plate (1.5 mL media) and cultured for 72 hours. As a negative control, conditioned media was collected from wild-type NIH 3T3 cells that were cultured under the same conditions. All experiments in which conditioned media was used included an equal fraction of conditioned media, mixing sFRP-containing conditioned media with wild-type conditioned media to achieve the stated sFRP conditioned media fraction.

#### Flow cytometry

Cell culture samples were harvested using 0.05% Trypsin (Life Technologies), resuspended in 1x Dulbecco PBS with 1% Calf Serum, and filtered through 40 µm strainers (EMD Millipore) to remove aggregates. Fluorescence intensity was analyzed on a BD LSR Fortessa flow cytometer (BD Biosciences). Data was analyzed with FlowJo.

#### Immunoblotting

Immunoblotting was performed using standard procedures. Briefly, cells were grown over 48 hours to confluence (~$5 \times 10^6$ cells) in NIH 3T3 media supplemented with 2% Calf Serum. Conditioned media was collected and cells were washed 1 time with ice cold PBS, then lysed for 5 minutes in 100µL ice cold RIPA buffer (Sigma, #R0278) with protease inhibitors (cOmplete Mini, Roche). Conditioned media and extracts were centrifuged for 5 minutes at 15,000xg before being mixed with reducing agent (Life Technologies) and LDS sample buffer (Life Technologies), then heated at 95˚C for 5 minutes. Protein samples were then centrifuged for 5 minutes at 15,000xg, and 15µL soluble protein was loaded into a pre-cast Bolt 4-12% Bis-Tris Plus gel (Invitrogen). Proteins were transferred using an iBlot2 (Invitrogen) at 23V for 7 min. The membrane was blocked with Licor TBS blocking buffer for 1 hour at 25˚C, then detected overnight at 4˚C with rabbit anti-HA monoclonal primary antibody (Cell Signaling, #3724S) at a 1:5000 dilution or rabbit anti-WNT3A monoclonal primary antibody (Abcam, ab219412) at a 1:1000 dilution, where applicable. As a loading control for cell extracts, the membrane was labeled with mouse anti-alpha-tubulin primary antibody (Cell Signaling, #3873) at a 1:10000 dilution. LiCor goat anti-mouse and goat anti-rabbit secondary antibodies were used at a 1:20000 dilution to detect primary antibodies, and membranes were imaged and quantified using a Licor Odyssey Clx fluorescence scanner.

#### Halo fusion protein design and labelling

We inserted a cassette that encoded gly-HiBit-gly-ser-Halo-iso-ala-ser-lys-pro-lys-gly-ala-ser in the human WNT3A coding sequence before position S19 (directly after the signal peptide). We chose the insertion site and linker design based on a previously published TurboID insertion at a conserved position in Wingless that preserved function in *Drosophila* expressing the tagged protein from the endogenous *wingless* locus (*49*). To label Halo-WNT3A in fixed samples, membrane-impermeant Halo-ligands (JF549i, gift from Dr. Luke Lavis) were added to a final concentration of 50 nM, and incubated at 25˚C for 15 minutes. Cells were washed 3x in PBS prior to imaging.

#### AlphaFold analysis

AlphaFold 3 was used for sFRP3 and Crescent protein structure predictions (*57*). Predicted structures from the top scoring models are shown. Visual representations were generated in PyMOL. Surface charge analysis was performed using the Adaptive Poisson-Boltzmann Solver (APBS) software in PyMOL (*79*).

#### Wnt signaling activity assays

For all experimental setups, cells were plated and cultured over 24 hours to confluence, then incubated with Wnt and sFRP treatments for 48 hours. In each plate, a “no sFRP” condition that was not treated with sFRP or plated with sFRP senders was included as a well position control. After treatment incubation, H2B-mCherry fluorescence in Wnt receivers was measured via flow cytometry, and mean fluorescence of the entire population was reported for each experiment.

***Media-supplied Wnt plating and treatment:*** Wnt receiver cells were cultured at $4 \times 10^4$ cells/well in a 96-well plate. After 24 hours, cells were incubated for 48 hours with a combination of 1) either recombinant mouse Wnt-3A protein diluted in standard culture media or conditioned media collected from WNT3A or Halo-WNT3A sender cells, and 2) either recombinant human sFRP protein diluted in standard culture media or titrated conditioned media collected from HA-sFRP sender cells, where applicable.

For cocultures with sFRP senders, Wnt receivers ($2 \times 10^4$ cells/well), sFRP senders, and wild-type NIH 3T3 cells were mixed and cocultured at a total of $1 \times 10^5$ cells/well in a 48-well plate. After 24 hours, cells were incubated for 48 hours with either recombinant mouse Wnt-3A protein diluted in standard culture media or conditioned media collected from WNT3A or Halo-WNT3A sender cells.

***Wnt sender coculture plating and treatment:***

Wnt receivers ($2 \times 10^4$ cells/well), Wnt senders ($2 \times 10^4$ cells/well), and wild-type NIH 3T3 cells were mixed and cocultured at a total of $1 \times 10^5$ cells/well in a 48-well plate. After 24 hours, cells were incubated for 48 hours with a combination of 1) 4-OHT to induce Wnt production from senders and 2) either recombinant human sFRP protein diluted in standard culture media or titrated conditioned media collected from HA-sFRP sender cells, where applicable.

For cocultures with sFRP senders, Wnt receivers ($2 \times 10^4$ cells/well), Wnt senders ($2 \times 10^4$ cells/well), sFRP senders, and wild-type NIH 3T3 cells were mixed and cocultured at a total of $1 \times 10^5$ cells/well in a 48-well plate. After 24 hours, cells were incubated for 48 hours with 4-OHT to induce Wnt production from senders.

#### sFRP and Wnt surface localization assays

***Media-supplied Wnt:*** Wild-type NIH 3T3 cells were cultured at $4 \times 10^4$ cells/well in 96-well glass-like polymer imaging plates. Cells were grown over 48 hours, then incubated for 1 hour at 37˚C with 40% conditioned media from

Halo-WNT3A senders and 40% conditioned media from HA-sFRP senders, diluted in standard culture media. For experiments performed in parallel with Wnt sender cocultures, cells were instead incubated with Halo-WNT3A and HA-sFRP conditioned media for 24 hours at 37˚C (**Fig. S3A-B**). Cells were then prepared for Halo labelling and immunofluorescence.

To measure Wnt and sFRP cell surface dissociation over time, a separate well of NIH 3T3 cells was prepared for each time point. After 1 hour incubation with Halo-WNT3A and HA-sFRP conditioned media, the media was replaced with standard culture media containing no Wnt or sFRP at 25˚C. Then, each well was fixed at the designated time intervals and prepared for Halo labelling and immunofluorescence.

***Media-supplied Wnt, heparinase treatment:*** Wild-type NIH 3T3 cells were cultured over 48 hours as described previously, then incubated for 90 minutes at 37˚C with 10 µL standard culture media, 40 µL conditioned media from Halo-WNT3A senders, 40 µL conditioned media from HA-sFRP senders, and 10 µL 10X *Bacteroides* Heparinase Reaction Buffer (New England Biolabs, #B0735), supplemented with one of the following: 1) 1 µL *Bacteroides* Heparinase I (New England Biolabs, #P0735), 2) 1 µL *Bacteroides* Heparinase II (New England Biolabs, #P0736), 3) 1 µL *Bacteroides* Heparinase I + 1 µL *Bacteroides* Heparinase II, or 4) no heparinase. Cells were then prepared for Halo labelling and immunofluorescence.

***Wnt sender cocultures:*** Halo-WNT3A senders ($5 \times 10^4$ cells/well) and wild-type NIH 3T3 cells ($2 \times 10^5$ cells/well) were mixed at a 1:4 ratio and cocultured in 24-well imaging plates. Cocultures were incubated for 24 hours, then induced to produce Halo-WNT3A with 4-OHT and treated with 40% conditioned media from HA-sFRP senders. After 24 hour incubation, cells were prepared for Halo labelling and immunofluorescence.

#### Immunofluorescence

Cells were fixed for 15 minutes in 1% paraformaldehyde (PFA) in PBS, washed 1x with PBS, and incubated with 50 µM JF549i in PBS for 15 minutes at 25˚C to label Halo-tagged proteins. Cells were washed 3 times and blocked for 1 hour at 25˚C in IP blocking buffer comprising 5% normal goat serum in PBS. Cultures were incubated overnight at 4˚C with rabbit anti-HA primary antibody (Cell Signaling, #3724S), diluted 1:2000 in IP blocking buffer. Cells were washed 3x with PBS, and incubated for 1h with goat anti-rabbit secondary antibody conjugated to AF-647 (Invitrogen, #A-21245) diluted 1:2000 in IP blocking buffer. Cells were incubated with WGA-488 diluted 1:1000 and DAPI diluted 1:5000 in PBS for 10 minutes, then washed 2x in PBS prior to imaging.

For some experiments, cells were instead fixed in 4% PFA in PBS (**Fig. S5A-B**). However, we observed in Halo-WNT3A sender cells that these conditions lead to membrane permeabilization, while fixation in 1% PFA does not (**Fig. S4A**). This raises the possibility that some of the sFRP and Wnt fluorescence measured in these particular experiments may be intracellular, instead of being purely localized to cell surfaces. To examine Wnt accumulation under conditions where only extracellular Halo-WNT3A is labeled, wild-type NIH 3T3 cells were treated with Halo-WNT3A and HA-sFRP for 1 hour, then incubated with JF549i in NIH 3T3 media at 25˚C for 10 minutes. Cells were then washed 3x in PBS, fixed in 4% PFA in PBS, washed 3x in PBS, and subjected to the immunofluorescence protocol described previously (**Fig. S4B-C**). Under these conditions, Halo-WNT3A fluorescence qualitatively matched previously observed phenotypes where samples were fixed prior to staining, suggesting that sFRPs specifically regulate cell surface Wnt accumulation.

#### Widefield microscopy image quantification

Images were collected on a Nikon ECLIPSE Ti2 inverted microscope. All image analysis was performed using a customized Matlab program.

To quantify Halo-WNT3A and HA-sFRP fluorescence on wild-type NIH 3T3 cells treated with conditioned media, a rolling-ball algorithm ($r = 50$ pixels) was was used to subtract uneven background illumination from the Halo-WNT3A and HA-sFRP channels of each image. A threshold was applied to the Halo-WNT3A channel to remove bright regions corresponding to debris. Halo-WNT3A and HA-sFRP fluorescence were then quantified by computing the mean fluorescence across the entire image. To normalize for non-specific Halo-ligand and antibody fluorescence, mean “background” fluorescence from stained untreated wild-type NIH 3T3 cells was subtracted from each treatment condition.

#### Confocal microscopy image quantification

Images were collected on a Leica Stellaris 8 confocal microscope. All image analysis was performed using a customized Matlab program and ImageJ macro.

***Cell membrane and sender cell mask generation:*** WNT3A senders were labeled with membrane-localized mTurquoise2, and cell membranes were labeled with WGA-488 following immunofluorescence staining. Confocal Z-series spanning through the cell layer (step size = 1µm) were collected. For each Z-slice in a given Z-series, to generate a cell membrane mask, each pixel in the image was identified as cell membrane (1) or non-cell membrane (0) based on a fixed threshold. For Wnt sender cocultures, a fixed threshold was also applied to generate a Wnt sender mask, whereas a “receiver” (non-Wnt sender) mask was generated by first performing cellular segmentation on membrane images with CellPose3, then removing any cell masks with mTurquoise2 fluorescence above a fixed threshold (*80*). Wnt sender membrane and receiver membrane masks were then generated by computing overlap with the cell membrane mask. Cell surface Halo-WNT3A and HA-sFRP fluorescence were quantified by taking a mean across all pixels within each mask, over the entire Z-series. To normalize for non-specific Halo-ligand and antibody fluorescence, mean “background” fluorescence from stained untreated wild-type NIH 3T3 cells was subtracted from each treatment condition.

***Colocalization analysis:*** To quantify colocalization between cell surface Halo-WNT3A and HA-sFRP for each Z-series, the Pearson correlation coefficient was computed between Halo-WNT3A and HA-sFRP across all pixels within the cell membrane mask.

### Supplementary Text

#### The two-compartment model of ligand-receptor interaction

##### Simulations

*Framework*

The two-compartment system is described by a set of eight coupled ordinary differential equations, where separate equations were used to describe “surface” and “non-surface” levels of species that can move between the two compartments (Wnt, sFRP, sFRP-Wnt). Simulations of these coupled ODEs were performed in MATLAB (R2024b) using the ode15s solver.

Simulations proceed in two steps: (1) pre-equilibration and (2) simulation of Wnt production.

*Pre-equilibration:* We assume that the concentrations of sFRP and Fzd are at steady-state prior to initiation of Wnt production. This steady state corresponds to the solution of the differential equations with $W = 0$ (note that this yields $C_S = 0$, $C_{S,med} = 0$, and $C_F = 0$). For each simulation, we computed the steady-state solution analytically.

*Simulation of Wnt production:* The pre-equilibrated system constitutes the initial parameters for simulation of Wnt production. At time $t = 0$, Wnt production was initiated and the simulation was run forward in time until steady state was reached. Here, simulations were deemed to be at steady state at time $t_i$ if, over the subsequent 1 minute in simulation time, none of the species changes by more than 0.1%. In Figure 7, we present $C_F$, the Wnt-Fzd complex, as an approximation of steady-state Wnt signaling activity. For the same timepoint, we also present the total surface Wnt ($W + C_F + C_S$), alongside its distribution between “active” ($W + C_F$) and “inactive” ($C_S$) forms.

##### Parameter selection

For the two model scenarios in which Wnt is produced in different compartments, all parameters were kept the same except the Wnt production rates ($\alpha_{W,ns}$, $\alpha_{W,s}$): 1) Non-surface compartment Wnt production: $\alpha_{W,ns} > 0$, $\alpha_{W,s} = 0$; 2) Surface compartment Wnt production: $\alpha_{W,ns} = 0$, $\alpha_{W,s} > 0$. For both model scenarios, Wnt production rates were set such that ~20% of Fzd was Wnt-bound at steady state in the absence of sFRP. To vary the dose of sFRP across parameter sets, a range of sFRP production rates in the non-surface compartment were selected. For simplicity, we assume that in both the surface and non-surface compartments, both Wnt and sFRP are subject to similar degradation pathways. We therefore set Wnt and sFRP degradation rates to be equal in the surface and non-surface compartments; exact rates were selected based on fitted parameters for Hedgehog ligand (*50*). Fzd and Fzd-Wnt complex production and degradation rates were set based on fitted parameters for Patched receptor and Patched-Hedgehog, with the rationale that Wnt binding induces Fzd degradation via endocytosis (*50, 81*). Baseline Fzd-Wnt interaction kinetics were set approximately based on published binding rates for FZD2-WNT3A (*82*). For simplicity, Wnt-surface association and dissociation rates were set to be equal and arbitrarily slow, reflecting experimentally observed slow Wnt movement between compartments in the absence of sFRP. For model generalizability, we also assume that sFRP-Wnt interaction kinetics are equal in the surface and non-surface compartments, and that sFRP and sFRP-Wnt have the same surface interaction kinetics. See **Table S2** for the full list of baseline parameters.

In the characteristic curves shown in **Figure 7B**, we test whether the activities of natural sFRPs can be recapitulated by this minimal model. As a baseline, Crescent-Wnt binding kinetics were set based on published binding rates for sFRP1-WNT3A; to qualitatively match our experimental observations, sFRP3-Wnt binding affinity was then set arbitrarily higher than Crescent-Wnt binding affinity by both reducing $k_{on,W\text{-}S}$ and increasing $k_{off,W\text{-}S}$ (*65*). To estimate sFRP-surface interaction kinetics from our data, we made a simplifying assumption that $k_{in,S}$ is not affected by genetic perturbations, such that a given sFRP homolog and its mutants have comparable $k_{in,S}$. Exact sFRP3-4A and Crescent-surface dissociation rates ($k_{out,S}$) were determined by fitting measurements of sFRP surface retention after washout to a one-term exponential decay function (**Fig. 4D**). Relative sFRP3 vs. sFRP3-4A vs. Crescent surface affinities ($K_{eq,surf\text{-}S}$) were estimated based on measurements of sFRP surface localization after 1 hour incubation (**Figs. 3C, 5F**), with the caveat that although equal concentrations of sFRP were used in these experiments, saturation of sFRP binding sites on the surface could lead to an underestimation of relative $K_{eq}$ for sFRPs with high surface affinity. Relative $k_{in,S}$ of sFRP3 and Crescent were then determined from the exact $k_{out,S}$ and relative $K_{eq,surf\text{-}S}$ estimations for sFRP3-4A and Crescent, given $k_{in,S} = k_{out,S}/K_{eq,surf\text{-}S}$. As these estimates only produced relative surface interaction rates for sFRP3 and Crescent, an arbitrary baseline $k_{in,S}$ was set for Crescent to qualitatively match our experimental observations, such that the model predicted both a weak agonist effect at intermediate [Crescent] and Wnt surface depletion at high

[Crescent]. sFRP3 $k_{in,S}$ and $k_{out,S}$ were then extrapolated from Crescent $k_{in,S}$ and $k_{out,S}$. See **Table S3** for the parameter sets selected for the characteristic curves.

In the heatmaps shown in **Figure 7C**, we explore the dependence of sFRP activity on sFRP-surface affinity and sFRP-Wnt affinity. sFRP-surface dissociation rates ($k_{out,S}$) and sFRP-Wnt unbinding rates ($k_{off,W-S}$) were both varied over a range, while all other parameters were fixed. For simplicity, sFRP-Wnt binding rate $k_{on,W-S}$ was set equal to Crescent-Wnt $k_{on,W-S}$ used in **Figure 7B,** and sFRP-surface association rate was arbitrarily set to be 100-fold faster than Wnt-surface association rate. See **Table S4** for the parameter ranges selected for the heatmaps.

In **Figures 7D and S6**, we explore the dependence of sFRP activity on its surface interaction kinetics. Wnt-surface interaction rates were fixed as in **Figures 7B-C**. Meanwhile, instead of only varying $k_{out,S}$, both sFRP-surface association rates ($k_{in,S}$) and $k_{out,S}$ were varied together over a range, such that sFRP-surface affinity ($K_{eq,surf-S}$) was fixed at a value determined by the ratio between $k_{in,S}$ and $k_{out,S}$. In **Figure 7D**, characteristic curves are plotted for a single $k_{off,W-S}$ and a limited set of $K_{eq,surf-S}$; in **Figure S6**, both $k_{off,W-S}$ and $K_{eq,surf-S}$ are varied over a range for different $k_{in,S}$. See **Tables S5-S6** for a full list of parameters.

#### Two-compartment model equations

The experimental data presented here suggests that sFRPs regulate Wnt activity through a balance between surface enrichment via sFRP-heparan sulfate interactions and sequestration of Wnt away from Fzd receptors. We built a mathematical model of the Fzd-Wnt-sFRP interaction that incorporates transfer of Wnt and sFRP between a surface and non-surface compartment, to build intuition about how the balance between Wnt surface enrichment and sequestration leads to our experimental observations. The coupled ODEs that describe this model are detailed in this section.

We assume that Wnt ($W$) and Fzd ($F$) bind reversibly to form a complex ($C_F$) with association rate $k_{on,W-F}$ and dissociation rate constant $k_{off,W-F}$, resulting in dissociation constant $K_{D,W-F} = \frac{k_{off,W-F}}{k_{on,W-F}}$:

$$W + F \underset{k_{off,W-F}}{\overset{k_{on,W-F}}{\rightleftarrows}} C_F$$

We assume that the pool of non-surface Wnt is inactive and unable to interact with receptors, potentially due to binding to non-surface interacting species like afamin or other extracellular carrier proteins. The dynamics of $F$ and $C_F$ are then:

$$\frac{dF}{dt} = \alpha_F - \beta_F F + k_{off,W-F} C_F - k_{on,W-F} FW \tag{A.1}$$

$$\frac{dC_F}{dt} = -\beta_{CF} C_F - k_{off,W-F} C_F + k_{on,W-F} FW \tag{A.2}$$

where the production rate for $F$ is $\alpha_F$, the degradation rate constant for $F$ is $\beta_F$, and the degradation rate constant for $C_F$ is $\beta_{CF}$.

We also assume that in both the surface and non-surface compartments, $W$ and sFRP ($S$) bind reversibly to form a complex ($C_S$) with association rate $k_{on,W-S}$ and dissociation rate constant $k_{off,W-S}$, resulting in dissociation constant $K_{D,W-S} = \frac{k_{off,W-S}}{k_{on,W-S}}$:

$$W + S \underset{k_{off,W-S}}{\overset{k_{on,W-S}}{\rightleftarrows}} C_S$$

Furthermore, we make the following assumptions about $W$, $S$, and $C_S$ exchange between the surface and non-surface compartments:

(1) $W$ interacts with the surface compartment with association rate $k_{in,W}$ and dissociation rate $k_{out,W}$, resulting in equilibrium constant $K_{eq,surf-W} = \frac{k_{out,W}}{k_{in,W}}$.

(2) $S$, and $C_S$ both interact with the surface compartment with association rate $k_{in,S}$ and dissociation rate $k_{out,S}$, resulting in equilibrium constant $K_{eq,surf-S} = \frac{k_{out,S}}{k_{in,S}}$.

$$W \underset{k_{in,W}}{\overset{k_{out,W}}{\rightleftarrows}} W_{ns}$$

$$S \underset{k_{in,S}}{\overset{k_{out,S}}{\rightleftarrows}} S_{ns}$$

$$C_S \underset{k_{in,S}}{\overset{k_{out,S}}{\rightleftarrows}} C_{S,ns}$$

The dynamics of $W$, $S$, and $C_S$ in the surface compartment are then:

$$\frac{dW}{dt} = \alpha_{W,s} - \beta W + k_{off,W-S}C_S - k_{on,W-S}SW + k_{off,W-F}C_F - k_{on,W-F}FW - k_{out,W}W + k_{in,W}W_{ns} \tag{A.3}$$

$$\frac{dS}{dt} = \alpha_{S,s} - \beta S + k_{off,W-S}C_S - k_{on,W-S}SW - k_{out,S}S + k_{in,S}S_{ns} \tag{A.4}$$

$$\frac{dC_S}{dt} = -\beta C_S - k_{off,W-S}C_S + k_{on,W-S}SW - k_{out,S}C_S + k_{in,S}C_{S,ns} \tag{A.5}$$

where the production rate for $W$ is $\alpha_{W,s}$, the production rate for $S$ is $\alpha_{S,s}$, and the rate constants for degradation of $W$, $S$, and $C_S$ are all assumed to be equal at $\beta$.

Meanwhile, the dynamics of $W_{ns}$, $S_{ns}$, and $C_{S,ns}$ in the non-surface compartment are as follows:

$$\frac{dW_{ns}}{dt} = \alpha_{W,ns} - \beta W_{ns} + k_{off,W-S}C_{S,ns} - k_{on,W-S}S_{ns}W_{ns} + k_{out,W}W - k_{in,W}W_{ns} \tag{A.6}$$

$$\frac{dS_{ns}}{dt} = \alpha_{S,ns} - \beta S_{ns} + k_{off,W-S}C_{S,ns} - k_{on,W-S}S_{ns}W_{ns} + k_{out,S}S - k_{in,S}S_{ns} \tag{A.7}$$

$$\frac{dC_{S,ns}}{dt} = -\beta C_{S,ns} - k_{off,W-S}C_{S,ns} + k_{on,W-S}S_{ns}W_{ns} + k_{out,S}C_{S,ns} - k_{in,S}C_{S,ns} \tag{A.8}$$

where the production rate for $W_{ns}$ is $\alpha_{W,ns}$, the production rate for $S_{ns}$ is $\alpha_{S,ns}$, and the rate constants for degradation of $W_{ns}$, $S_{ns}$, and $C_{S,ns}$ are all assumed to be equal at $\beta$.

Parameter values were determined as described in the Supplementary Text (**Tables S2-S6**).

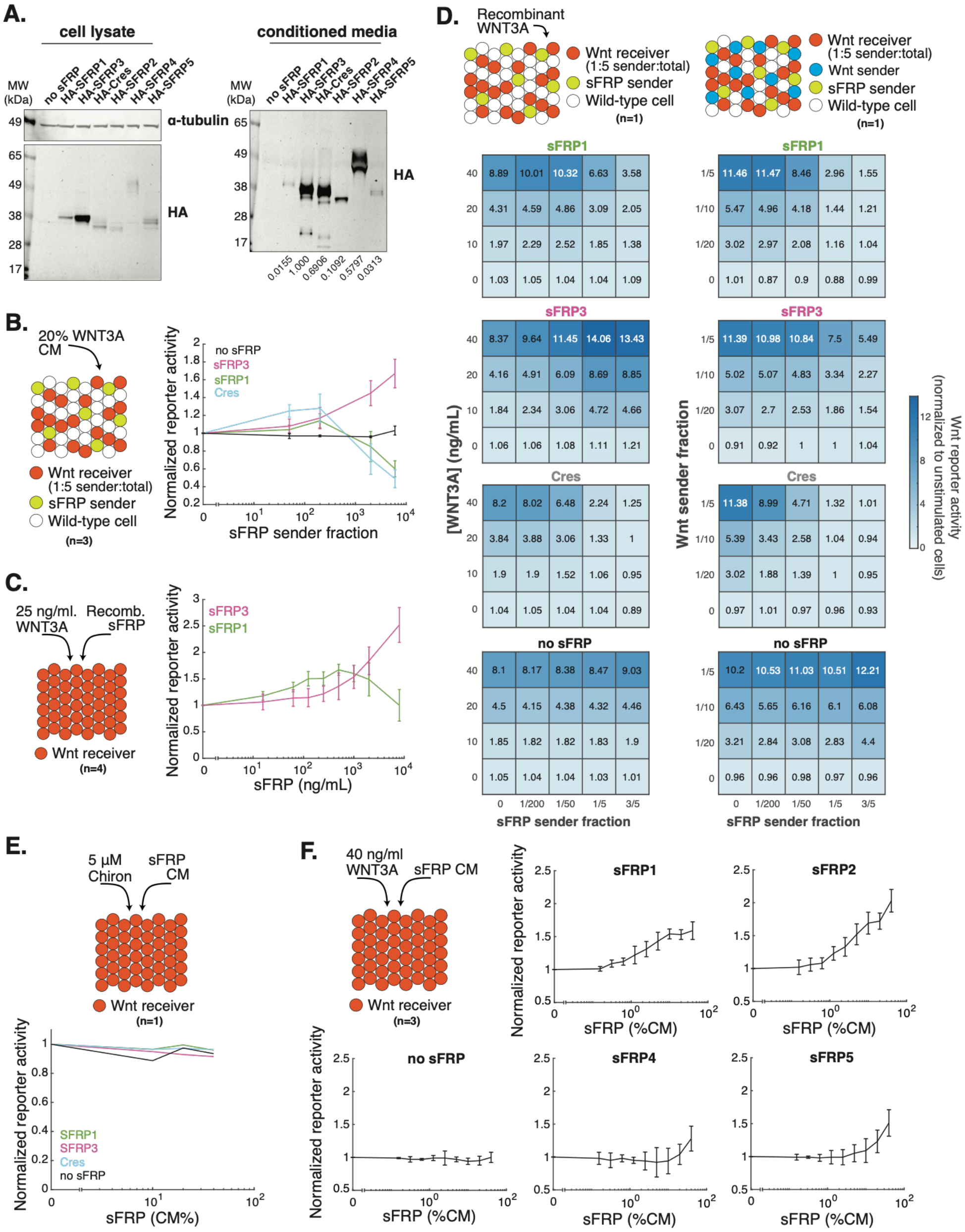


**Figure S1. Cell line validation.**
**(A)** Expression of HA-tagged wild-type sFRP paralogs from sFRP sender cell lines. HA-sFRP concentration detected in the conditioned media relative to HA-SFRP3 senders is listed below each lane. **(B)** Reporter activity in Wnt receivers cocultured with sFRP senders and treated with 20% WNT3A conditioned media. sFRP senders were titrated with wild-type cells to achieve different doses of sFRP. Mean reporter activity normalized to “no sFRP” condition is reported as mean±SD (n=3 biological replicates per group). **(C)** Reporter activity in Wnt receivers treated with 25 ng/ml recombinant WNT3A and different doses of recombinant sFRPs. Mean reporter activity normalized to “no sFRP” condition is reported as mean±SD (n=4 biological replicates per group). **(D)** Reporter activity in Wnt receivers treated with different doses of both WNT3A and sFRP. Mean reporter activity is normalized to untreated Wnt receivers. (Left) Wnt receivers were cocultured with titrated sFRP senders and treated with different doses of recombinant WNT3A. (Right) Wnt receivers were cocultured with Wnt senders and sFRP senders, each titrated with wild-type cells. **(E)** Reporter activity in Wnt receivers treated with 5 µM Chiron and titrated sFRP conditioned media. Mean reporter activity is normalized to Wnt receivers treated with only Chiron. **(F)** Reporter activity in Wnt receivers treated with 40 ng/ml recombinant WNT3A and titrated SFRP1/2/4/5 conditioned media. Mean reporter activity normalized to “no sFRP” condition is reported as mean±SD (n=3 biological replicates per group).

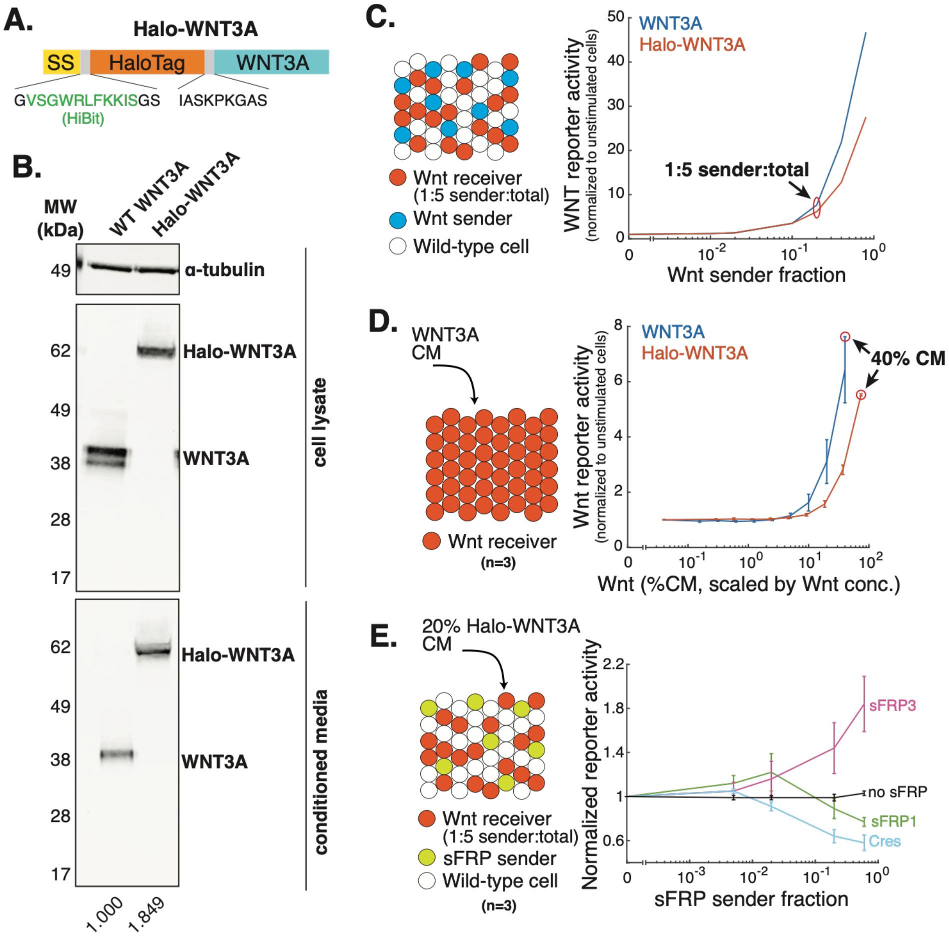


**Figure S2. Halo-WNT3A validation.**
**(A)** Halo-WNT3A construct design, based on a previously-published TurboID-Wg allele (*49*). **(B)** WNT3A expression from wild-type WNT3A and Halo-WNT3A sender cell lines. WNT3A concentration detected in the conditioned media relative to wild-type WNT3A senders is listed below each lane. **(C)** Reporter activity in Wnt receivers cocultured with wild-type WNT3A senders or Halo-WNT3A senders, titrated with wild-type cells. Mean reporter activity is normalized to untreated Wnt receivers. **(D)** Reporter activity in Wnt receivers treated with titrated WNT3A or Halo-WNT3A conditioned media. [WNT3A] is scaled by relative protein concentration produced by each sender cell line, as measured in panel (B). Mean reporter activity normalized to untreated Wnt receivers is reported as mean±SD (n=3 biological replicates per group). **(E)** Reporter activity in Wnt receivers cocultured with titrated sFRP senders and treated with 20% Halo-WNT3A conditioned media. Mean reporter activity normalized to “no sFRP” condition is reported as mean±SD (n=3 biological replicates per group).

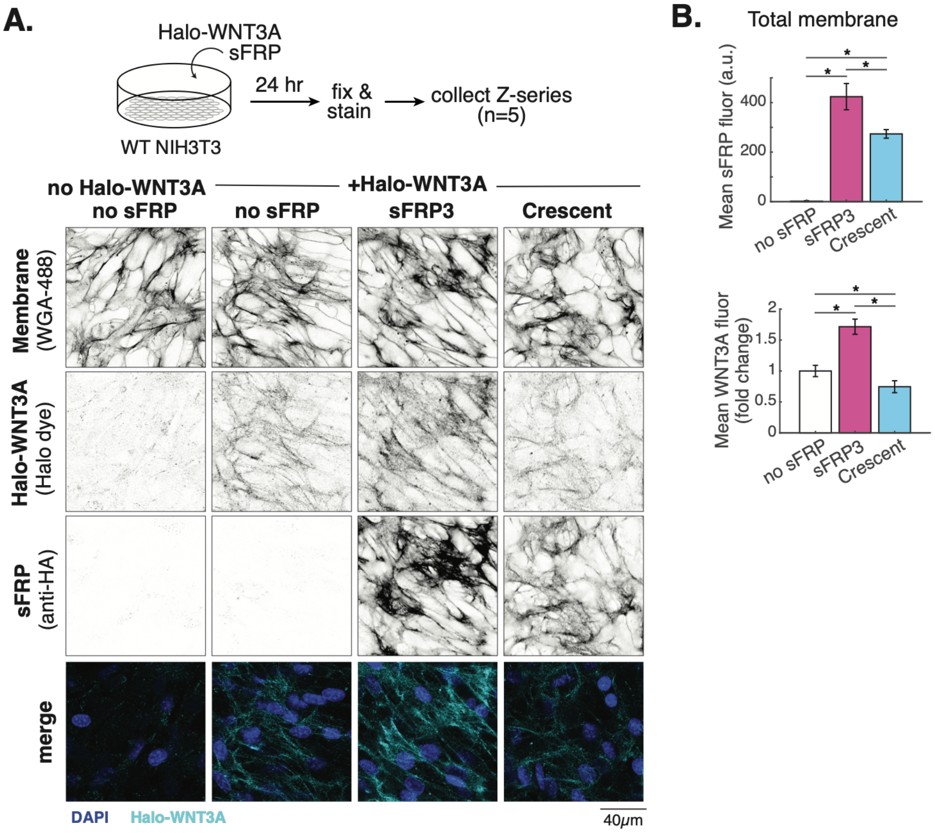


**Figure S3. sFRP enriches media-supplied WNT3A on cell surfaces after 24 hour incubation. (A)** (Top) Wild-type NIH 3T3 cells were treated with HA-sFRP and Halo-WNT3A conditioned media for 24 hours, then fixed and stained under non-permeabilizing conditions. (Bottom) Representative slices of confocal Z-series, showing surface localization of HA-sFRP and Halo-WNT3A in cells treated as described. **(B)** Quantification of mean HA-sFRP and fold change Halo-WNT3A surface localization in cells treated as in panel (A). Mean±SD are reported for each treatment (n=5 biological replicates per group); (*) denotes statistical significance using a two-tailed t test with a Bonferroni-corrected threshold of $\alpha=0.0167$.

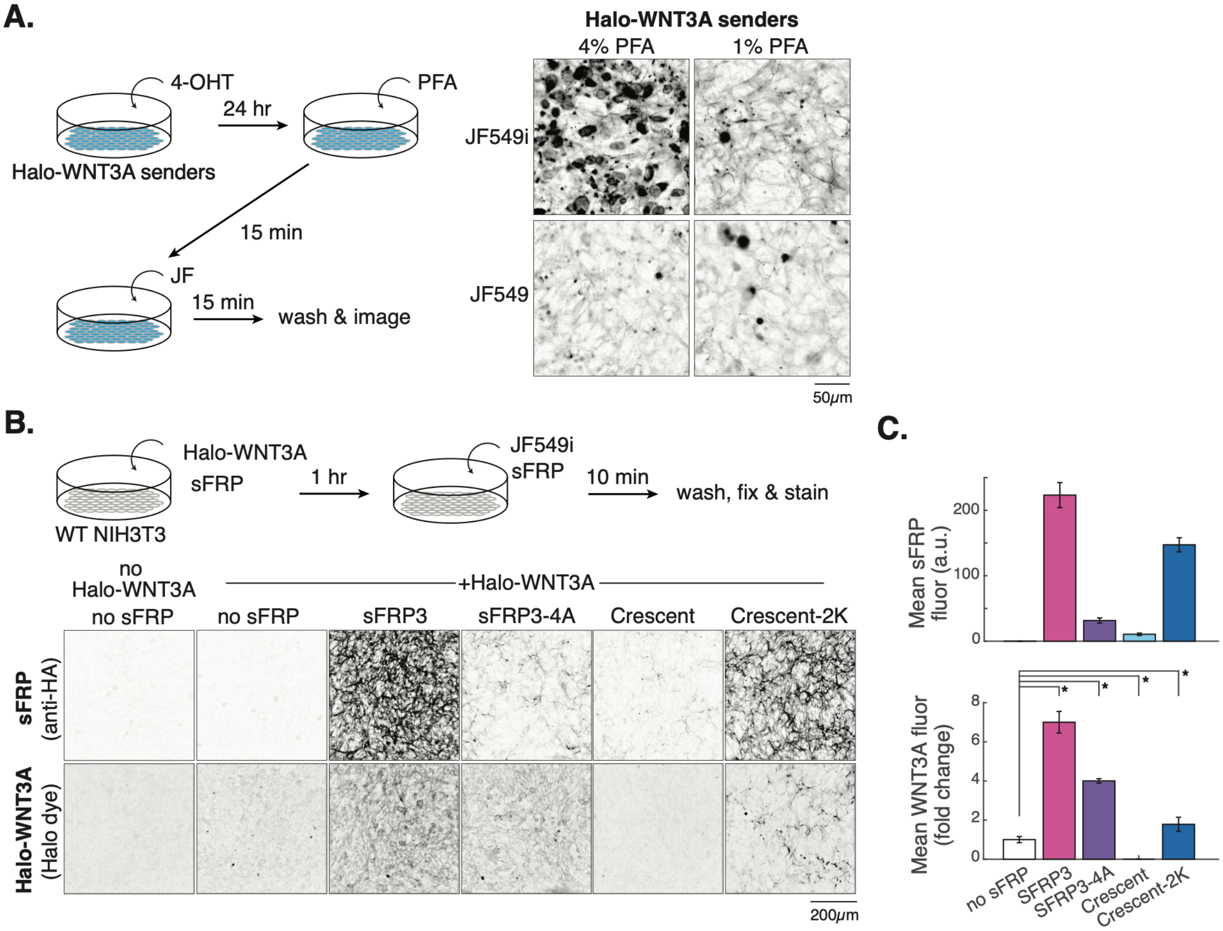


**Figure S4. Evaluation of sample fixation and imaging protocols.**

**(A)** Fixation with low concentrations of PFA is required to avoid permeabilizing cell membranes. Halo-WNT3A senders were induced with 4-OHT for 24 hours, then fixed in different concentrations of PFA and stained with a membrane-impermeant Halo dye (JF549i), with a membrane-permeant Halo dye (JF549) as a control. **(B)** WNT3A accumulation in the presence of sFRPs can be detected before sample fixation. (Top) Wild-type NIH 3T3 cells were treated with HA-sFRP and Halo-WNT3A conditioned media for 1 hour, stained with Halo dye in the presence of HA-sFRP for 10 minutes, and fixed for IF. (Bottom) Surface localization of Halo-WNT3A in the presence or absence of wild-type SFRP3 and Crescent and surface localization mutants. **(C)** Quantification of mean HA-sFRP and fold change Halo-WNT3A surface localization in cells treated as in panel (B). Error bars denote standard deviation across 9 technical replicates, and (*) denotes statistical significance using a two-tailed t test with a Bonferroni-corrected threshold of $\alpha=0.0125$.

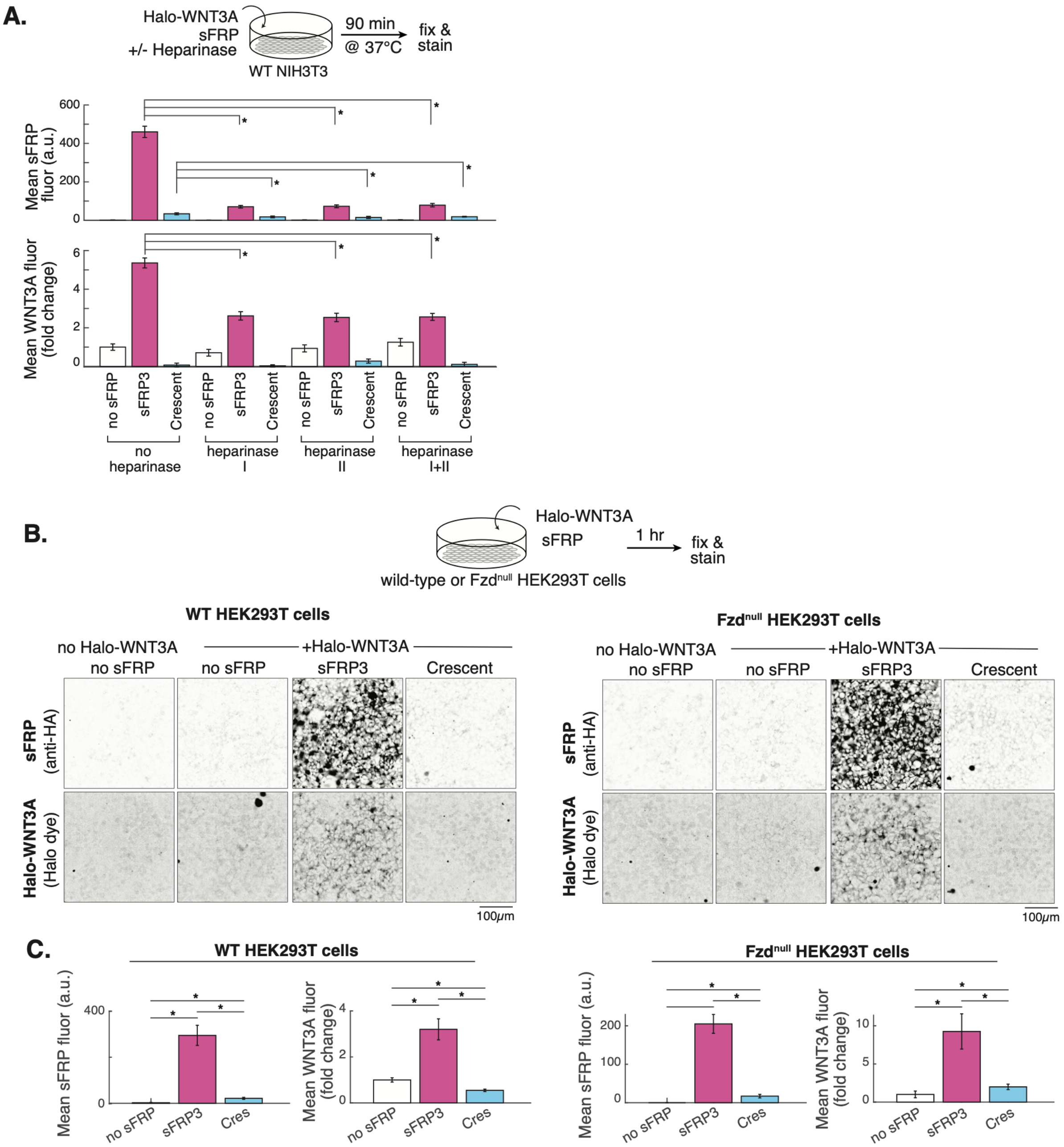


**Figure S5. WNT3A and sFRP surface enrichment depends on heparan sulfate, but not Fzd. (A)** HA-sFRP and Halo-WNT3A surface localization in cells treated with HA-sFRP conditioned media, Halo-WNT3A conditioned media and different combinations of Heparinase I and II, then 90 minutes later fixed and stained. Mean±SD are reported for each treatment (n=9 biological replicates per group); (*) denotes statistical significance using a two-tailed t test with a Bonferroni-corrected threshold of $\alpha=0.0083$ (top) or $\alpha=0.0167$ (bottom). **(B)** (*Top*) Wild-type or Fzd-null HEK293T cells (*58*) were treated with HA-sFRP and Halo-WNT3A for 1 hour, then fixed and stained. (*Bottom*) Representative images of Halo-WNT3A surface localization in the presence or absence of wild-type SFRP3 and Crescent. **(C)** Quantification of mean HA-sFRP and fold change Halo-WNT3A surface localization in cells treated as in panel (A). Mean±SD are reported for each treatment (n=4 biological replicates per group); (*) denotes statistical significance using a two-tailed t test with a Bonferroni-corrected threshold of $\alpha=0.0167$.

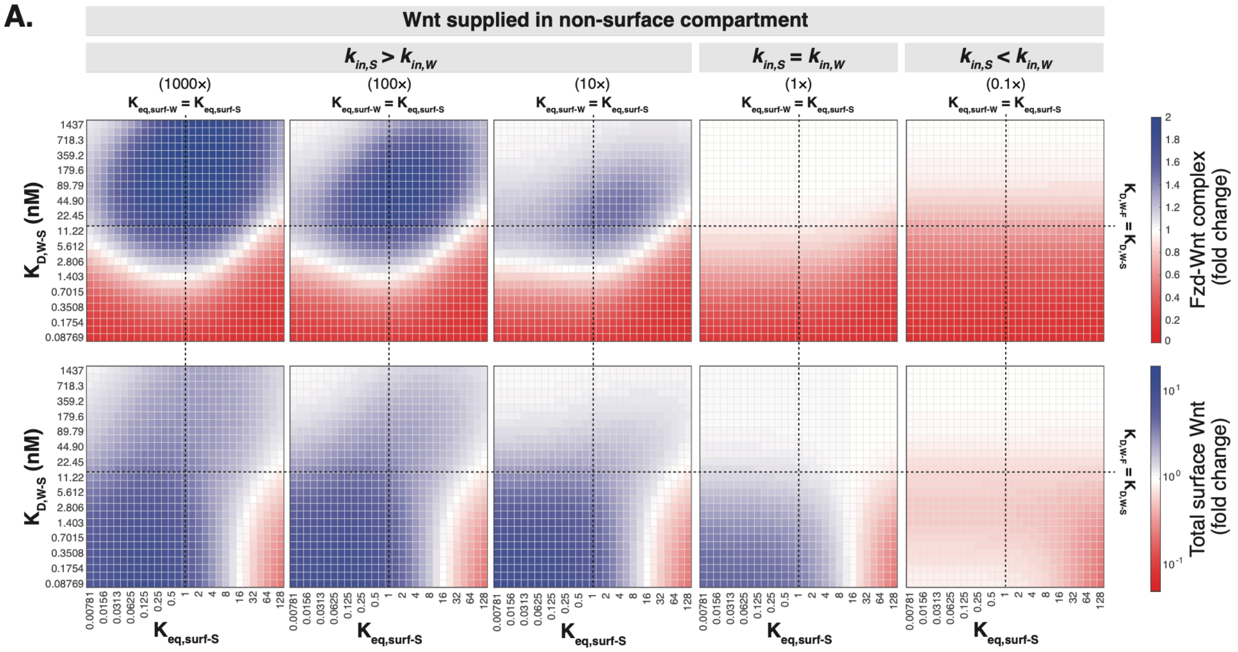



**Figure S6. Dependence of sFRP agonistic activity on kinetics persists over a range of sFRP-surface and sFRP-Wnt affinities.**
Parameter scan to define requirements for sFRP agonistic activity, when both Wnt and sFRP are produced in the non-surface compartment, with an initial sFRP concentration of 20.9 nM. In each heatmap, a two-parameter search over sFRP-Wnt affinity ($K_{D,W-S}$) and sFRP-surface affinity ($K_{eq,surf-S}$) was performed with fixed $k_{on,W-S}$ and $k_{in,S}$ and varied $k_{off,W-S}$ and $k_{out,S}$. Across each set of heatmaps, $k_{in,S}$ was varied (*left* to *right*) such that sFRP-surface interaction kinetics were faster, equal to, or slower than Wnt-surface interaction kinetics, by the factor displayed above each plot. Across a range of sFRP-Wnt and sFRP-surface affinities, sFRPs only enhance Wnt activity when $k_{in,S} > k_{in,W}$; otherwise, sFRPs only inhibit Wnt activity.

**Table S1. DNA constructs used in the study**

| Construct Name | Promoter | Gene | Refseq | Antibiotics | Role in this study |
|---|---|---|---|---|---|
| Super PiggyBac Transposase Expression Vector [$] | *CMV* | PiggyBac transposase | N/A | N/A | To facilitate the integration of target vectors |
| PB-PGK-ERT2-GAL4-T2A-H2B-mTurquoise2 | *PGK* | *ERT2-GAL4* | N/A | Blastomycin | To generate inducible senders expressing human WNT3A |
| | | *H2B-mTurquoise2* | | | |
| PB-UAS-WNT3A | *UAS* | *WNT3A* | NM_033131.4 | Hygromycin | |
| PB-UAS-Halo-WNT3A | *UAS* | *Halo-WNT3A* | NM_033131.4 | Hygromycin | To generate inducible senders expressing Halotagged human WNT3A |
| PB-EF1α-HA-SFRP3 | *EF1α* | *HA-SFRP3* | NM_011356.4 | Hygromycin | To generate senders constitutively expressing HA-tagged mouse SFRP3 |
| PB-EF1α-HA-SFRP3-4A | *EF1α* | *HA-SFRP3* | NM_011356.4 | Hygromycin | To generate senders constitutively expressing HA-tagged mouse SFRP3 with 4 alanine substitutions in the lysine-rich C-terminal domain (R288A, K292A, R294A, H295A) |
| PB-EF1α-HA-Crescent | *EF1α* | *HA-Crescent* | NM_001088556 | Hygromycin | To generate senders constitutively expressing HA-tagged *Xenopus* Crescent |
| PB-EF1α-HA-Crescent-2K | *EF1α* | *HA-Crescent* | NM_001088556 | Hygromycin | To generate senders constitutively expressing HA-tagged *Xenopus* Crescent with 2 lysine substitutions in the lysine-rich C-terminal domain (A273K, H282K) |
| PB-EF1α-HA-Crescent[C126A] | *EF1α* | *HA-Crescent* | NM_001088556 | Hygromycin | To generate senders constitutively expressing HA-tagged *Xenopus* Crescent with with an alanine substitution of the CRD cysteine in the putative interdomain disulfide bond |
| PB-EF1α-HA-Crescent[C167A] | *EF1α* | *HA-Crescent* | NM_001088556 | Hygromycin | To generate senders constitutively expressing HA-tagged *Xenopus* Crescent with an alanine substitution of the NTR cysteine in the putative interdomain disulfide bond |

| | | | | | |
|---|---|---|---|---|---|
| PB-EF1α-HA-SFRP1 | *EF1α* | *HA-SFRP1* | NM_013834.3 | Hygromycin | To generate senders constitutively expressing HA-tagged mouse SFRP1 |
| PB-EF1α-HA-SFRP2 | *EF1α* | *HA-SFRP2* | NM_009144.2 | Hygromycin | To generate senders constitutively expressing HA-tagged mouse SFRP2 |
| PB-EF1α-HA-SFRP4 | *EF1α* | *HA-SFRP4* | NM_016687.4 | Hygromycin | To generate senders constitutively expressing HA-tagged mouse SFRP4 |
| PB-EF1α-HA-SFRP5 | *EF1α* | *HA-SFRP5* | NM_018780.3 | Hygromycin | To generate senders constitutively expressing HA-tagged mouse SFRP5 |

$ Directly purchased from System Biosciences (#PB200PA-1)

**Table S2. Model parameters**

| Parameter | Description | Units | Value for Model 1 $^{\$}$ | Value for Model 2 $^{‡}$ |
|---|---|---|---|---|
| $\alpha_{W,s}$ | Free surface Wnt production rate | nM $min^{-1}$ | 0 | 0.006389 |
| $\alpha_{W,ns}$ | Free non-surface Wnt production rate | nM $min^{-1}$ | 0.017 | 0 |
| $\alpha_{S,s}$ | Surface sFRP production rate | nM $min^{-1}$ | 0 | |
| $\alpha_{S,ns}$ | Non-surface sFRP production rate | nM $min^{-1}$ | 0.5431 | |
| $\beta$ | Surface and non-surface Wnt, sFRP, sFRP-Wnt complex degradation rate | $min^{-1}$ | 0.00081346 | |
| $\alpha_F$ | Fzd production rate | nM $min^{-1}$ | 0.024 | |
| $\beta_F$ | Fzd degradation rate constant | $min^{-1}$ | 0.006 | |
| $\beta_{CF}$ | Fzd-Wnt complex degradation rate constant | $min^{-1}$ | 0.1539 | |
| $k_{on,W-F}$ | Fzd-Wnt complex association rate | $nM^{-1}$ $min^{-1}$ | 0.00162 | |
| $k_{off,W-F}$ | Fzd-Wnt complex dissociation rate constant | $min^{-1}$ | 0.0228 | |
| $k_{on,W-S}$ | sFRP-Wnt complex association rate | $nM^{-1}$ $min^{-1}$ | 0.002598 | |
| $k_{off,W-S}$ | sFRP-Wnt complex dissociation rate constant | $min^{-1}$ | 0.02916 | |
| $k_{in,W}$ | Free Wnt surface association rate constant | $min^{-1}$ | 0.0005 | |
| $k_{out,W}$ | Free Wnt surface dissociation rate constant | $min^{-1}$ | 0.0005 | |
| $k_{in,S}$ | sFRP surface association rate constant | $min^{-1}$ | 0.05 | |
| $k_{out,S}$ | sFRP surface dissociation rate constant | $min^{-1}$ | 0.05 | |

$ Model 1: Non-surface compartment Wnt production

‡ Model 2: Surface compartment Wnt production

**Table S3. Selected model parameters for Figure 7B**

| Parameter | Units | Value for “sFRP3” parameter set | Value for “Crescent” parameter set |
| --- | --- | --- | --- |
| $k_{on,W-S}$ | $nM^{-1}min^{-1}$ | 0.00130 | 0.00260 |
| $k_{off,W-S}$ | $min^{-1}$ | 0.933 | 0.0292 |
| $k_{in,S}$ | $min^{-1}$ | 0.016 | 0.008 |
| $k_{out,S}$ | $min^{-1}$ | 0.0326 | 0.163 |

**Table S4. Selected model parameters for Figure 7C**

| Parameter | Units | Value(s) |
| --- | --- | --- |
| $\alpha_{S,ns}$ | $nM\ min^{-1}$ | 0.0169 |
| $k_{on,W-S}$ | $nM^{-1}min^{-1}$ | 0.002598 |
| $k_{off,W-S}$ | $min^{-1}$ | 0.000228→3.73 |
| $k_{in,S}$ | $min^{-1}$ | 0.05 |
| $k_{out,S}$ | $min^{-1}$ | 0.000391→6.4 |

**Table S5. Selected model parameters for Figure 7D**

| Plot | Parameter | Units | Value | | | | |
|---|---|---|---|---|---|---|---|
| all | $k_{on,W-S}$ | $nM^{-1}\ min^{-1}$ | 0.002598 | | | | |
| | $k_{off,W-S}$ | $min^{-1}$ | 0.0292 | | | | |
| | $k_{in,S}$ | $min^{-1}$ | 0.00005 | 0.0005 | 0.005 | 0.05 | 0.5 |
| sFRP-surface affinity > Wnt-surface affinity | $k_{out,S}$ | $min^{-1}$ | 0.000005 | 0.00005 | 0.05 | 0.005 | 0.05 |
| sFRP-surface affinity = Wnt-surface affinity | | | 0.00005 | 0.0005 | 0.005 | 0.05 | 0.5 |
| sFRP-surface affinity < Wnt-surface affinity | | | 0.0005 | 0.005 | 0.05 | 0.5 | 5 |

**Table S6. Selected model parameters for Figure S6**

| Parameter | Units | Value(s) |
| --- | --- | --- |
| $\alpha_{S,ns}$ | nM $min^{-1}$ | 0.0169 |
| $k_{on,W\text{-}S}$ | $nM^{-1}$ $min^{-1}$ | 0.002598 |
| $k_{off,W\text{-}S}$ | $min^{-1}$ | 0.000228→3.73 |
| $k_{in,S}$ | $min^{-1}$ | 0.00005→0.5 |
| $K_{eq,surf\text{-}S}$ | unitless | 0.00781→128 |
